# An adhesion-dependent process terminates convergence flows in zebrafish embryos

**DOI:** 10.64898/2026.12.15.773812

**Authors:** Swetha Nagarajan, Marko Popović, Sundar Ram Naganathan

## Abstract

During development, embryos must actively terminate morphogenetic movements at the right point to achieve precise tissue shapes and sizes. One such prominent tissue-shaping process is convergence-extension, which in vertebrates shapes the body axis of the entire embryo. Although the mechanisms that drive convergence flows have been extensively explored, what terminates these flows remains poorly understood. Here, we show that in the somites and presomitic mesoderm of zebrafish embryos, convergence flows consistently arrest at specific mediolateral dimensions. Notably, perturbation of Wnt/PCP and Nodal signalling slows convergence but does not change the mediolateral dimension at which mesodermal tissues eventually stop converging, indicating that the arrest is not simply set by the activity of these pathways and does not occur at a fixed time. Instead, we find that the arrest coincides with a temporal increase in membrane N-cadherin levels, which correlates with the extent of convergence over time. Modulating N-cadherin levels shifts the end point of convergence, resulting in a change in the final mediolateral dimension of the somite through altered cell rearrangements and tissue deformation. We thus propose that an increase in N-cadherin-mediated adhesion acts as a mechanical brake that participates in the arrest of large-scale convergence flows in the embryo.

## Introduction

Convergence-extension is a prevalent morphogenetic process during embryo development, where cell flows and rearrangements drive tissue shape changes in a directional manner. This tissue shaping process, widely studied in multiple species across contexts, including gastrulation^1–4^, notochord extension^5–7^, neural tube closure^8–10^, kidney tubule formation^11^, cochlear^12^ and craniofacial morphogenesis^13,14^, primarily leads to the thinning of a tissue in one direction with a simultaneous extension in an orthogonal direction. Such anisotropic tissue shape changes are driven by both local and long-range tissue mechanics^3,15–20^, as well as biochemical signalling^1,2,21^, and the underlying cellular behaviours have been extensively characterised. Once convergence flows are triggered, little is known, however, about the mechanisms that terminate convergence. This is important as the resultant tissue dimensions emerging from these flows should depend not only on the dynamics of the process itself, but also on when to terminate convergence.

To address this problem, we studied how convergence flows terminate in the presomitic mesoderm (PSM) and somites of zebrafish embryos. Convergence flows begin around 70% epiboly (about 7 hours post fertilisation (hpf)) and continue for several hours^1^. It is unknown when precisely convergence terminates in the PSM and somites, but some mediolateral movement of cells in the PSM, indicating convergence, have been observed until the 12 somite stage (15 hpf)^22^. Wnt/PCP signalling has been shown to regulate polarised cell behaviours, and cell intercalations during convergence^23–25^, and perturbations to this pathway are known to result in wide somites, a phenotype associated with slower convergence^26,27^. While the mechanisms that drive convergence have been exclusively studied during active phases of cell movements in the mesoderm, it remains unknown when tissue-scale convergence precisely terminates and whether mechanical and/or signalling cues facilitate the termination.

## Results

We first determined when convergence terminates in the PSM and somites by imaging zebrafish embryos in a multiview light-sheet microscope from the one somite stage to the fifteen somite stage. We used a previously established multiview deconvolution and map projection module^28^(Supplementary Video 1), followed by adapting the Segment Anything for Microscopy (SAM) machine-learning tool^29^ to segment the PSM and somites (Fig. 1a, Fig. S1a; Materials and Methods). We then analysed the change in mediolateral (ML) length at four distinct regions (somite 3; 200 µm, 350 µm and 450 µm posterior to somite 3, which will later give rise to somites 7, 10 and 12 respectively) spanning the anteroposterior axis at these early stages (Fig. 1a,b). Measurements were performed after the formation of somite 3, when the lateral boundaries of somites and the PSM could first be clearly demarcated. The initial ML length was increasingly higher towards the posterior and all analysed regions followed a similar convergence dynamics with an initial rapid decrease in length followed by a slower phase (Fig. 1c). To measure when the tissue stabilised, indicating negligible tissue-scale convergence, which we defined as convergence termination, we fitted straight lines over a sliding window and determined the time point when the rate of change in length was less than 10 µm (average cell length in S-3 was 15.1 µm, 95% confidence interval (CI) = [15.0, 15.3], Fig. S4e) over a period of an hour and continued to remain below this threshold (Fig. S1b,c). Convergence termination followed an anterior-posterior sequence, with the ML length of somite 3 stabilising by 13.6 hours post fertilisation (hpf) (95% CI = [12.9, 14.3]), and more posterior regions stabilising later (Fig. 1d). Although the time taken for stabilisation was different along the AP axis, tissues tended to stabilise at similar ML lengths irrespective of the analysed region (Fig. 1c). Interestingly, comparing ML length changes of the corresponding left-right regions, we observed instances where convergence stabilised on the two sides at similar lengths but at different time points, suggesting that the termination of left-right convergence could occur independently (Fig. S1d). This is consistent with a previous report, where at similar stages, anteroposterior (AP) length adjustments in somites were shown to occur independently on the left-right sides^28^. Finally, convergence terminated after (somites 3 and 7), during (somite 10) or before (somite 12) somite formation (Fig. 1e), suggesting that the observed dynamics is independent of somite morphogenesis.

**Figure 1:**
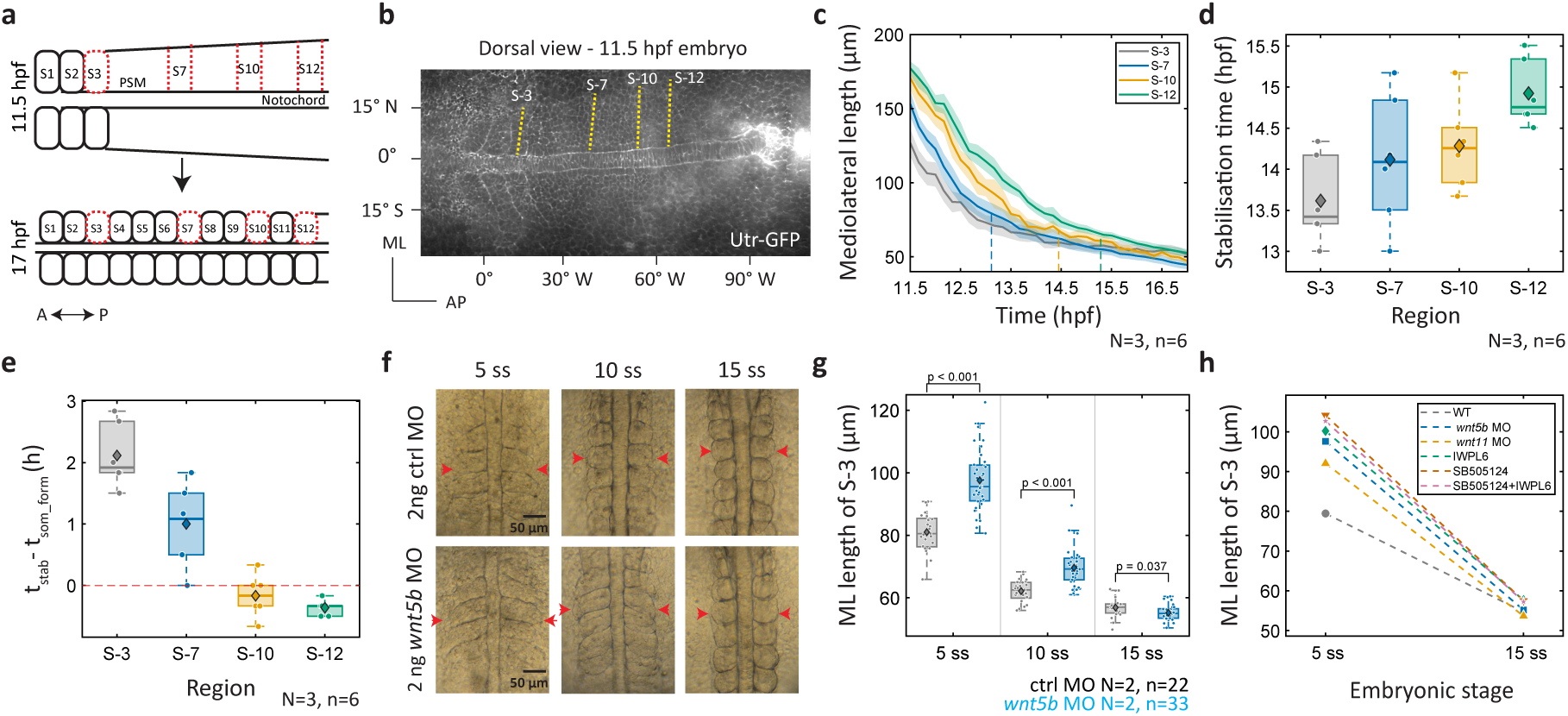
Signalling determines the kinetics but not the end point of convergence. **a)** Schematic of analysis regions (marked in red) from 11.5 hours post fertilisation (hpf) to 17 hpf. **b)** Representative map projected image of a 11.5 hpf embryo with yellow dashed lines indicating the increasing mediolateral (ML) length in the analysed regions along the anteroposterior axis. **c)** Plot of ML length as a function of time in the four analysed regions. Dashed vertical lines indicate time points when respective somites form; shaded regions, standard error of the mean. **d)** Stabilisation time indicative of negligible convergence shown for the four analysis regions. Dots represent individual somites; solid horizontal line, median; diamond marker, mean. **e)** Relative comparison of stabilisation time (*t_stab_*) and morphological somite formation time (*t_som form_*) in the four analysis regions. **f)** Representative brightfield images of control and *wnt5b* morphants at 5 somite stage (ss), 10 ss and 15 ss. Red arrowhead marks somite 3. **g)** ML length of control and *wnt5b* morphants at the 5 ss, 10 ss and 15 ss. N, number of clutches; n, total number of embryos. Dots represent individual embryos in the box plots. **h)** Comparison of ML length at the 5 ss and 15 ss across signalling perturbations. See Fig. S2 for intermediate time points of ML length in signalling perturbations.

We next asked whether Wnt/PCP and Nodal signalling, which are known to regulate convergence in zebrafish embryos^1,30^, play a role in terminating convergence. Towards this, we perturbed Wnt signalling via morpholino against *wnt5b* or *wnt11* or by exposing embryos to IWP-L6, a drug that blocks secretion of Wnt ligands. In addition, we also blocked activin receptors using SB-505124 to block the Nodal signalling pathway. Given a similar convergence slowdown trend along the AP axis (Fig. 1c), we focused on somite 3 and followed its ML length using a brightfield microscope for periods of time much longer than previously assessed (Fig. 1f-h, Fig. S2). Consistent with previous reports^26,27^, somite 3 when assessed at the 5 somite-stage (ss) was wider than respective control embryos suggesting slower convergence in every perturbed condition (Fig. 1g,h, Fig. S2). Interestingly, when the same embryos were followed over time, the signalling perturbed embryos continued their slow convergence until the ML length eventually reached proportions similar to those of the control embryos by the 15-18 somite stages (Fig. 1g,h, Fig. S2). Together, these results suggested that Wnt and Nodal signalling primarily determine the kinetics of convergence, but are dispensable for setting the final ML dimension at which convergence terminates. These results also argue against convergence termination being set by a fixed timer and suggest that termination instead depends on the tissue reaching a specific mediolateral dimension.

We next investigated whether an underlying cellular-scale signature correlates with the slowdown of convergence in the PSM and somites. Towards this, we performed single-view light-sheet microscopy with high temporal resolution (Supplementary Video 2), and followed cellular-scale dynamics in somites 3 to 5, for 2 hours immediately after respective somite formation (Fig. 2a), which coincides with convergence slowdown in these regions. We first re-confirmed the ML length dynamics in these movies (Fig. S3a, d) followed by performing 3D cell tracking of all nuclei within these somites using Mastodon, a Fiji-based plugin^31^ (Supplementary Video 3). At early time points, we observed that cells farther from the notochord exhibited a higher mediolateral flow velocity (*v_ML_*) compared to those closer to the notochord (Fig. 2b), as expected when the whole somite narrows towards the notochord^25^. Over time, *v_ML_* gradually decreased until all the cells in the somite stopped their flows, indicating termination of convergence (Fig. 2c,d, see Fig. S3e for measurements in somites 4 and 5). In fact, flow in all directions (*v_AP_*, *v_ML_* and *v_DV_*) ceased over time (Fig. 2c). In agreement with the observation above that slowing of convergence is independent of morphological somite formation (Fig. 1e), the slowdown of mediolateral flow velocities during the end of convergence was not exclusive to somitic cells and was also observed in the PSM (Fig. S3f, g, Supplementary Video 4).

**Figure 2:**
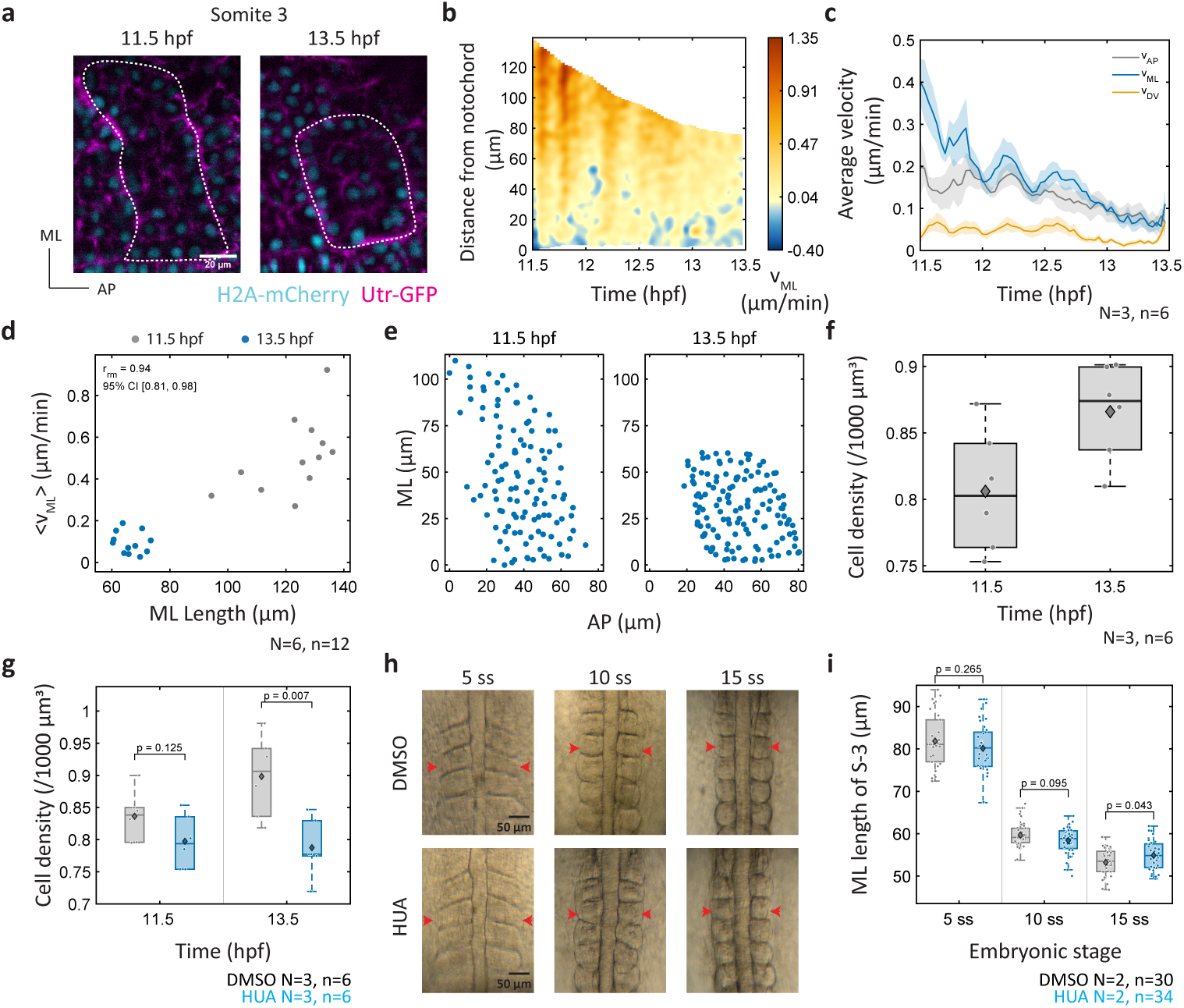
A density increase is not required for convergence termination. **a)** Representative images of somite 3 over time, white outline marks the somite boundary. **b)** Heatmap of ML flow velocity *v_ML_* of all cells within somite 3 from a representative embryo. hpf, hours post fertilisation. **c)** Spatially averaged anteroposterior (*v_AP_*), mediolateral (*v_ML_*) and dorsoventral (*v_DV_*) flow velocities over time for somite 3. N, number of embryos; n, number of somites; Shaded error bar, standard error of the mean. **d)** Correlation of *v_ML_* and ML length of somite 3 across embryos at 11.5 hpf and 13.5 hpf, *r_rm_*, repeated measures correlation coefficient. **e)** Scatter plot of nuclei within somite 3 at 11.5 hpf and 13.5 hpf showing convergence in mediolateral (ML) direction, with the plot also indicating an apparent increase in nuclear density (See Fig. S5 for quantification). **f)** Cell density measured from 3D segmentation of cells within somite 3 at 11.5 hpf and 13.5 hpf. **g)** Cell density of somite 3 for DMSO control and Hydroxyurea-Aphidicolin (HUA) treated embryos at 11.5 and 13.5 hpf. **h)** Representative brightfield images of DMSO and HUA treated embryos at 5 somite stage (ss), 10 ss and 15 ss. Red arrowhead marks somite 3. **i)** ML length of DMSO and HUA treated embryos at 5 ss, 10 ss and 15 ss. N, number of clutches; n, total number of embryos. Dots represent individual embryos in the box plots.

We next asked if the slowdown is triggered by a density-dependent process, a mechanism recently shown to be important in multiple contexts^32–34^. We first noted that the extracellular volume fraction within somites 3 to 5 was negligible (about 0.3%) at the start of our analysis, suggesting that these tissues are effectively confluent (Fig. S4c). However, on average, about 20% of the cells within these somites underwent cell divisions during this period (Fig. S6a). Given that there was no change in the total somite volume (Fig. S4d) and the general absence of apoptotic cells within somites at these stages, since every cell could be tracked for the entire duration of the analysis, we expect that these are reductive cell divisions. Consistent with this, we observed a decrease in cell volume over time (Fig. S4b). Together, this resulted in an effective increase in cell density (Fig. 2e,f). Treatment with Hydroxyurea and Aphidicolin reduced pHH3 staining by approximately 74% (Fig. S6b, c) and prevented the increase in cell density within somites (Fig. 2g). Under these conditions, both the kinetics of convergence slowdown and the final mediolateral length were comparable to controls (Fig. 2h,i), indicating that an increase in cell density is not required for convergence termination.

Having ruled out density as the trigger, we next asked whether an increase in cell-cell adhesion, could instead drive convergence termination. Adhesion has previously been implicated in jamming and unjamming transitions, but mostly when tissues move between non-confluent and confluent states^35–38^. As mentioned above, the somites are already effectively confluent throughout the analysis window. We therefore asked whether an increase in adhesion could trigger convergence flow arrest when tissues are already effectively confluent. Towards this, we first checked if a temporal change in membrane levels of N-cadherin (Cdh2) and E-cadherin (Cdh1) correlates with convergence slowdown in somite 3. By imaging the cdh2:cdh2-eGFP transgenic line, we observed a significant increase in membrane Cdh2 levels in the same embryo over time as convergence slowed down (Fig. 3a,b, d). A similar increase in Cdh2 levels was also observed through antibody staining (Fig. S7a-c), however no increase in membrane Cdh1 levels was observed (Fig. S7e, f). The temporal change in Cdh2 levels was not exclusive to a somite and could be also observed in the PSM, when convergence slowed down (Fig. 3c,d). Furthermore, posteriorly, the increase in Cdh2 levels occurred at later time points (by 14.5 hpf), mirroring the AP progression of convergence termination itself (Fig. 1c,d, Fig. 3c,e). Notably, we observed a negative correlation between Cdh2 levels and the ML length of somites (r = -0.62, 95% CI =[-0.79, -0.35]) (Fig. 3f), suggesting that N-cadherin levels act as a readout of the extent of convergence in a somite. Consistent with this, even when Wnt signalling was perturbed, which does not affect the ML dimension at which convergence terminates, the same correlation persisted (Fig. S7d).

**Figure 3:**
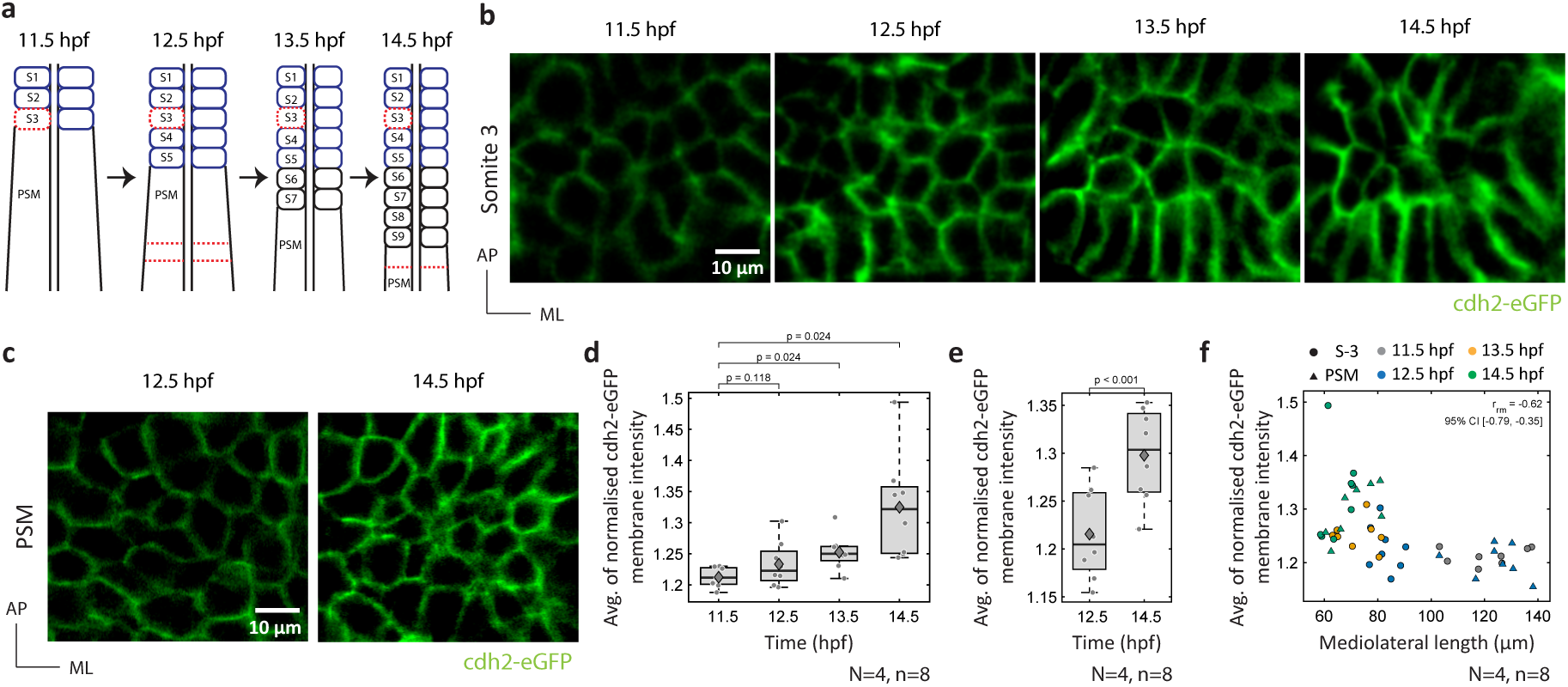
A temporal increase in N-cadherin levels correlates with convergence termination. **a)** Schematic of analysis regions (somite 3 and the PSM) at the indicated time points. **b)** Representative images of the cdh2:cdh2-eGFP transgenic line at the indicated time points in somite 3. A single representative slice along the middle of the tissue in the dorsoventral direction is shown in each image. Images are shown at the same brightness and contrast. **c)** Representative images of the cdh2:cdh2-eGFP transgenic line at the indicated time points in the PSM. A single representative slice along the middle of the tissue in the dorsoventral direction is shown in each image. Images are shown at the same brightness and contrast. **d,e)** Average of normalised cdh2-eGFP membrane intensity at the indicated time points in somite 3 (d) and the PSM (e). In the box plots, dots represent individual somites; solid horizontal line, median; diamond marker, mean. **f)** Correlation of cdh2-eGFP membrane intensity and the mediolateral length in somite 3 (S-3) and the PSM.

Given the correlation of ML length of tissues and N-cadherin levels, we tested whether perturbing cell-cell adhesion could affect the final ML dimension at which convergence terminated. Towards this, we first overexpressed N-cadherin by injecting *cdh2* mRNA in one of the two blastomeres at the 2-cell stage (Fig. 4a, top) and followed those embryos which had restricted one-sided expression at somitogenesis stages (Fig. 4a, bottom). The overexpression resulted in an approximately 12% increase in mean Cdh2 levels in the membrane (Fig. S8a, c). We observed that the overexpressed side had markedly wider somites than both the control embryos and the contralateral uninjected side (Fig. 4b,c) even at early stages, suggesting that early phases of convergence were affected. When followed over time, these embryos continued converging, but unlike Wnt/PCP and Nodal signalling perturbations (see Fig. 1f-h, figs2), somite 3 on the injected side remained wider compared to the uninjected side at the 15 ss (Fig. 4c). Consistent with this reduced convergence, the DV thickening was lesser in somite 3 (Fig. 4f). Notably, somites were likewise wider in the cdh2:cdh2-eGFP transgenic line that expresses Cdh2 above endogenous levels (Fig. S8e, f). We next asked whether reducing Cdh2 levels leads to increased convergence. Since it is well established that adhesion is required for convergence and cell rearrangements^39,40^, we performed a partial knockdown of Cdh2 using a morpholino by titrating an amount in which the initial cell flow velocities and the initial ML length of somite 3 were left unchanged when compared to wild type embryos (Fig. S8i, j). This knockdown condition resulted in an approximately 10% decrease in the mean Cdh2 levels in the membrane (Fig. S8b, d) as observed immediately after the formation of somite 3. Despite starting from the same ML length compared to the controls at the 5 ss, somite 3 in the morphants converged further and was narrower along the ML dimension and thicker along DV (Fig. 4d-f). Together, we conclude that modulating N-cadherin levels results in a change in the final ML dimension at which convergence terminates.

**Figure 4:**
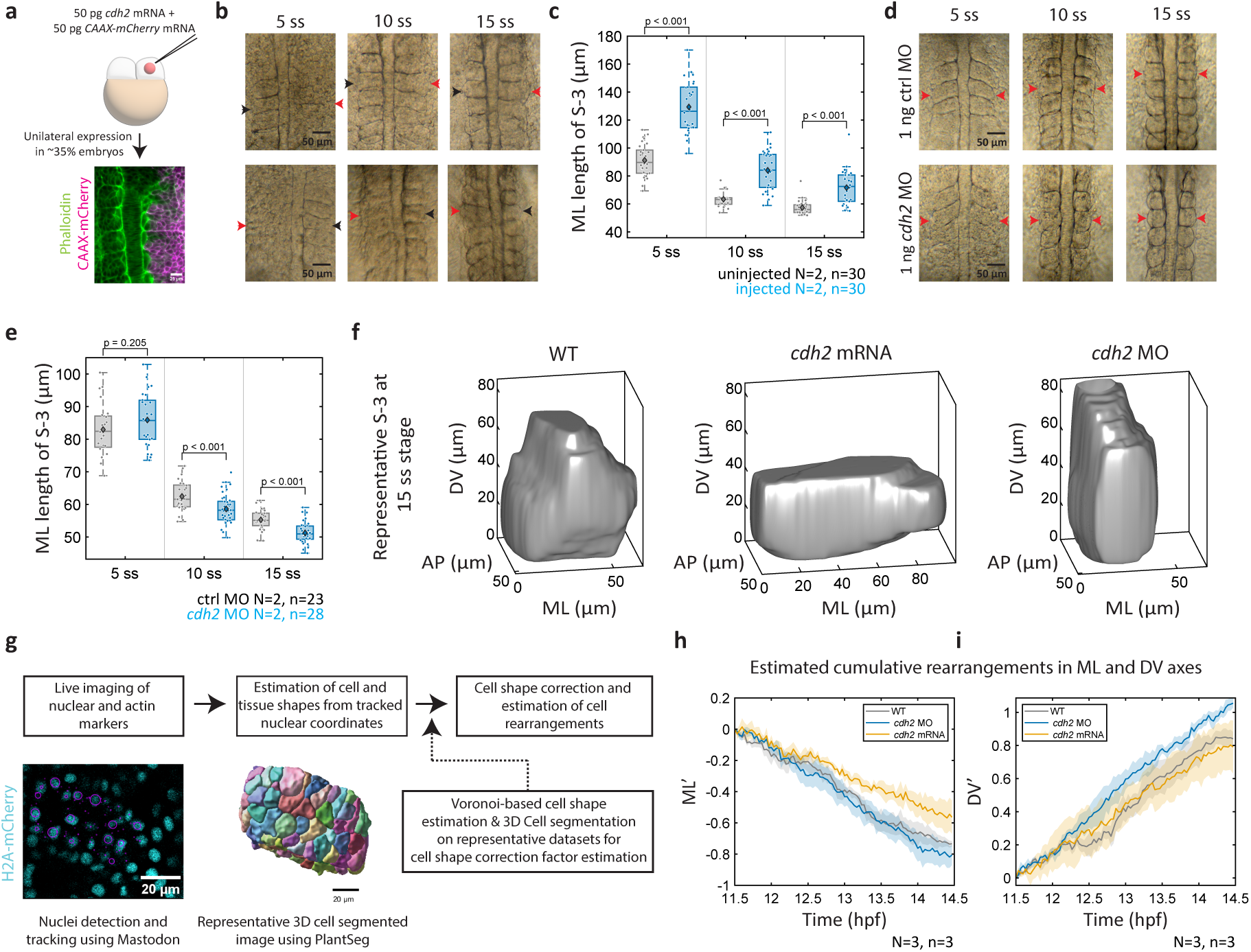
N-cadherin perturbation modifies the extent of convergence. **a)** Schematic of 2-cell-stage injection of *cdh2* mRNA and *CAAX-mCherry* mRNA (top). Representative image of restricted one-sided expression of the marker fluorophore at the 10 somite stage (ss) (bottom). **b)** Brightfield snapshots of representative embryos at indicated somite stages for the one-sided injection experiment. Red arrowheads, somite 3 on the overexpressing side; black arrowheads, somite 3 on the control side. **c)** Comparison of mediolateral (ML) length of somite 3 between the uninjected and the injected sides at the indicated stages. **d)** Brightfield snapshots of representative embryos at the indicated stages for control morpholino (MO) and *cdh2* MO conditions. Red arrowheads point to somite 3. **e)** Comparison of ML length of somite 3 for control MO and *cdh2* MO conditions at the indicated stages. In c and e, N, number of clutches; n, total number of embryos. **f)** Representative images showing mediolateral (ML) and dorsoventral (DV) extent of the somites at the 15 somite stage for the indicated conditions. Images of somite 3 were generated following 3D segmentation of phalloidin-stained embryos using Segment Anything for Microscopy (SAM). **g)** Flowchart of the analysis pipeline to extract cell and tissue shapes and to estimate the extent of rearrangements. **left)** Representative image of the detected and tracked nuclei in somite 3 using Mastodon, a Fiji plugin. **right)** Representative 3D cell segmented image of somite 3 obtained from PlantSeg NAPARI plugin followed by rendering using MATLAB. **h),i)** Estimated cumulative cell rearrangements along the mediolateral (ML) and dorsoventral (DV) dimensions for wild type (gray), *cdh2* morpholino (MO) (blue) and the injected side of *cdh2* overexpressed embryos (orange) for somite 3. The plotted quantity is the change of the somite shape minus the change of the corrected cell shape, Δ*Q_t_* − Δ*Q_s_*, along the axes ML*^’^* and DV*^’^* of the frame that rotates with the somite. It is dimensionless and equals the logarithmic change of the number of cells along that axis minus one third of the logarithmic change of the total number of cells (Supplementary Note). Shaded error bars, standard error of the mean.

To understand which cellular behaviours are modified when N-cadherin levels are perturbed, we performed high-resolution microscopy (Supplementary Videos 5,6), followed by 3D tracking of cells within somite 3 for 180 minutes post somite formation in each condition. We estimated tissue and cell shapes from tracked nuclear coordinates using convex hull and Voronoi-based approaches, as described previously^28,41^. Because Voronoi neighbours do not necessarily correspond to cells in direct contact, Voronoi-derived cell shapes are biased, particularly along the long axis of the somite (see Supplementary Note). We therefore corrected these shapes by comparison with directly segmented 3D cells (15 somites of wild-type, *cdh2* MO and *cdh2* mRNA-injected embryos; 63–136 segmented cells per somite; Fig. 4g, see Supplementary Note for detailed description). Comparing the cumulative tissue shape change with the contribution of cell shape changes allowed us to then estimate the remaining contribution of cell rearrangements. Consistent with previous reports^28^, we noted that in wild type embryos, somite shape changes were predominantly determined by cell rearrangements with minimal cell shape changes (Fig. 4h,i, Fig. S9a-c). We next asked what drives shape change in the Cdh2 perturbation conditions. We first observed that similar to the wild type, cell shape changes were small compared with the somite shape changes in the Cdh2 perturbation conditions (Fig. S9a-c). The overexpression condition showed on average fewer rearrangements along ML (Fig. 4h), while the morphants exhibited more rearrangements than the wild type (evident in the DV direction; Fig. 4i). The difference in the extent of rearrangements between conditions was also apparent in the cumulative change in the number of cells along the converging (ML) and extending (DV) directions (Fig. S9d, e). Together, these results suggest that cell rearrangements modulated by N-cadherin levels underlie the tissue-scale shape changes in the somite. These observations also suggest that, in wild type embryos, the observed increase in N-cadherin levels over time (Fig. 3) could limit cell rearrangements and thus contribute to convergence termination.

## Discussion

Convergence-extension has been widely studied across species for several decades particularly in early embryos through the explant system in *Xenopus*^2^, during *Drosophila* germ band elongation^19^ as well as in zebrafish^1^. Surprisingly, however, the mechanisms by which collective tissue-scale movements of cells slow down, thereby terminating this prominent morphogenetic process, have remained poorly understood. By studying convergence flows in the zebrafish PSM and somites, we show here that Wnt/PCP signalling determines only the kinetics of this process and does not play a major role in flow termination. Instead, the termination of convergence coincides with an increase in cadherin localisation at the membrane, and changing N-cadherin levels shifts the mediolateral dimension at which convergence terminates, thereby suggesting a mechanical contribution to the arrest.

Our findings are complementary to a previous report that described an N-cadherin-dependent fluid to solid transition that was observed spatially from the tail bud progenitor zone to the PSM in zebrafish embryos, which is required for unidirectional tissue elongation^42^. Supporting this, a spatially graded expression of N-cadherin was later observed from the tail bud to the PSM^43^. Here we show that, in addition, there exists a temporal increase in N-cadherin levels in the PSM and somites that coincides with the termination of convergence flows. This temporal increase shifts progressively posteriorly, mirroring the progression of convergence termination itself. Because this temporal increase in N-cadherin levels precedes substantial tailbud elongation, it is possible that this pre-patterns the graded material properties^42^ that is later required for the elongation.

Blocking cell divisions prevented the increase in cell density but left convergence and its termination unchanged, indicating that a density-driven jamming transition^32,34^ is not required for convergence arrest. Two alternatives remain. In the first, the tissue solidifies while the forces that drive convergence persist, as in an adhesion-driven jamming transition. In the second, the driving forces weaken or the resistance to deformation grows until the two balance, while the tissue remains fluid. An increase in adhesion could contribute to either scenario, by rigidifying the tissue or by shifting this balance. Both scenarios are consistent with our observations, and distinguishing them will require measuring whether the forces that drive convergence persist after arrest. Beyond adhesion, external forces from neighbouring tissues and tissue surface tension^28^ could also contribute to the resistance that arrests convergence, and their roles remain to be tested.

The somite tissues, with an extracellular volume fraction of only about 0.3%, are effectively confluent throughout our analysis period. In vertex^44,45^ and Voronoi^46^ models of confluent tissues, an increase in adhesion relative to cortical tension reduces the tension of cell-cell interfaces and lowers the energy barriers to cell rearrangements. In our experiments, higher levels of N-cadherin were associated with fewer rearrangements and less convergence, contrary to this expectation. This difference suggests that N-cadherin affects cell rearrangements through mechanisms beyond a reduction of interfacial tension. For example, N-cadherin could change cortical tension, or slow the relative motion of neighbouring cells, as in a recent vertex model in which adhesion also resists this motion^47^.

The mechanisms underlying the increase in membrane N-cadherin levels during convergence termination remain an open question. Across systems, PCP signalling has been shown to modulate the dynamics, levels, and stability of various cadherin complexes^48–58^. However, since Wnt perturbations only slow the convergence without changing the final mediolateral dimension at which tissues terminate convergence, Wnt/PCP signalling may not be the dominant regulator of the observed increase in membrane N-cadherin levels. Alternatively, the balance between cortical tension and adhesion could regulate N-cadherin levels, as described for E-cadherin in other contexts^59–61^. Given the correlation between N-cadherin levels and the degree of convergence (Fig. 3f, S7d), it is possible that N-cadherin complexes are mechanosensitive in this context, thus coupling tissue deformation to final tissue dimensions. Whether this is the case and whether changes in N-cadherin stability or nanoscale clustering are involved remains to be tested.

More broadly, the mechanisms that terminate morphogenetic processes are, in general, far less understood than those that drive them. Where examined, termination of a morphogenetic process has typically been linked to changes in signalling (e.g. termination of neuromast deposition in the zebrafish lateral line via downregulation of Wnt signalling^62^) or cell state (e.g termination of axis elongation in chick via loss of mesodermal identity^63^). Our work suggesting an adhesion-dependent mechanical arrest of convergence provides a complementary view, and whether a mechanical process operates similarly in other contexts to stop morphogenetic movements remains to be seen.

## Materials and Methods

### Zebrafish maintenance and husbandry

Wild-type (Tübingen) and transgenic zebrafish were maintained under standard husbandry conditions, and embryos were obtained by natural spawning. The *Tg(h2az2a:h2az2a-mCherry)* line (originally from the lab of Gilbert Weidinger), amd *Tg(h2az2a:h2az2a-GFP)* line (originally from the lab of Campos-Ortega) were sourced from the lab of Andrew Oates. The *Tg(actb2:MA-2xmNeonGreen)* line (originally from the lab of Sean Megason) was obtained from Otger-Campas’s lab. The *TgBAC(cdh2:cdh2-eGFP)*line (originally from the lab of Darren Gilmour) was obtained from Chinmoy Patra’s lab. The *Tg(actb2:GFP-utrCH)* line (originally from the lab of CP Heisenberg) was obtained from Mahendra Sonawane’s lab.

Double-transgenic lines *Tg(actb2:GFP-utrCH; h2az2a:h2az2a-mCherry)*, and *Tg(actb2:MA-2xmNeonGreen;h2az2a:h2az2a-mCherry)* were generated by outcrossing the respective single-transgenic parent lines. Heterozygous progeny from these outcrosses were propagated and used to obtain embryos for imaging. Immediately after fertilisation, the embryos were collected and maintained at 28 °C for drug treatments and fixation for immunostaining, or at 33 °C until the stage of interest for live imaging experiments.

### Sample preparation for light-sheet imaging

Polytetrafluoroethylene tubes (STW15, AdTech) were cleaned as described previously^64^. The cleaned tubes were cut into smaller (2-2.5 cm) pieces and straightened by heating at 70 °C for 10 minutes. Two to three embryos at 50-70% epiboly stages were mounted in the tubes in 0.25% low melting agarose (A9414, Sigma) in E3 buffer as described previously^65^. For the multiview imaging experiments, 1 µL of fluorescent beads (L3280, Sigma) was added to 15 mL of the agarose solution before sample preparation (see Nagarajan et al.,^65^ for further extensive details on sample preparation). The prepared samples were kept at 33 °C until the bud stage for multiview imaging. For embryos on which single cell tracking was performed, the prepared samples were kept at 33 °C until the 2-somite stage before starting imaging.

### Multiview light-sheet imaging

The Zeiss Lightsheet 7 system equipped with a 20X/1NA detection objective, two 10X/0.2NA illumination objectives, and two PCO edge 4.2 cameras (with a pixel size of 6.5 µm by 6.5 µm) was used for imaging. The sample chamber was filled with freshly prepared E3 buffer and set at a temperature of 28.5 °C about 30 minutes before imaging. Transgenic embryos with nuclei (H2A-mCherry) and actin (Utr-GFP) markers were imaged from eight views, every 45° to get a complete 360° view of the embryo, from the bud stage to 17-somite stage, every 10 minutes. Imaging conditions were as follows: 1X optical zoom, light-sheet thickness 4.9 µm, GFP - 488 nm laser, 10% laser power, 30 ms exposure, BP filter 505-545, mCherry - 561 nm laser, 15% laser power, 30 ms exposure, LP filter 585. 100-140 Z-stacks with an interval of 2 µm were acquired in each view. Before imaging, the tube was moved along the y-axis to image the fluorescent beads with the same acquisition settings, which was used for image registration as described^65^. The acquired movies were subjected to the image processing steps as described below.

### Image processing and analysis for multiview movies

Images of the fluorescent beads were used to register the views of interest using BigStitcher^66^, a Fiji plugin, using the rotation invariant registration option. The registration information was transferred to the embryos and refined further by performing translation invariant registration using nuclei as markers. The registered images for each time point and channel were fused using the Image Fusion option with 2X downsampling and saved separately. The fused images were split into blocks of 512x512 pixels with an overlap of 32 pixels using a custom-written Python code. Each block was deconvolved using a previously published MATLAB code employing Wiener–Butterworth deconvolution^67^ that was modified for batch processing and the blocks were stitched again to give the complete image. Deconvolved images were map-projected to show the entire anteroposterior axis of the embryo in a single 2D plane, as described previously^28^. Briefly, a multilayered equirectangular cylindrical projection was performed: concentric layers spaced 2 µm apart around the estimated embryo radius were each unwrapped onto a 2D map, by converting each map position (latitude, longitude) to Cartesian coordinates and assigning the corresponding pixel value from the 3D image. Because embryos were mounted with the notochord along the circumference of the tube, somites lay within 15° of the equator, where distortion is negligible. Pixel size varies with the radius of each projection layer, so measurements in each z-slice were converted to physical units using that slice’s pixel size.

Segmentation was performed on the map projected images using the Segment Anything for Microscopy’s Napari plugin^29^. Somites 3, 7, 10, 12 and the presomitic mesoderm were segmented in 2D in the z-slice that represented the middle of the tissue along the DV axis, using the vit-h model using point and outline prompts. The mediolateral lengths for each region were calculated using a custom Python code. For each segmented object, the code locates the lateral and medial boundaries (next to the notochord) of the object using a raster scan and fits a straight line to these boundaries. The mediolateral length was defined as the length of the line obtained by joining the midpoints of the lateral and medial boundary lines obtained from the fits. For posterior somites, until the morphological boundary was first visible (defined as the time point when the posterior boundary is visible through all z-slices of the tissue), the mediolateral length was calculated by estimating the ML length where the prospective somite would form, assuming an AP length of 50 µm for each somite.

To determine when convergence flows stabilised, we quantified the rate of change of ML length over time. Raw ML length traces were first smoothed with a Savitzky–Golay filter over a 5-time point window. The rate of change at each time point was then estimated as the slope of a line fitted to 11 consecutive time points, corresponding to 100 min. Stabilisation was defined as the first window in which the magnitude of the fitted slope fell below 10 µm h^-1^ and remained below this threshold for all subsequent windows, and the stabilisation time was taken as the central time point of that window.

### Imaging for cell tracking

To obtain movies for cell tracking, single view light-sheet imaging was performed with embryos expressing H2A-mCherry and Utr-GFP using the same parameters as described above in the multiview light-sheet imaging section, except that imaging was done from the 3-somite stage to the 11-somite stage at 2 minute intervals with an optical zoom of 1.4X.

For embryos with unilateral overexpression of *cdh2* mRNA, confocal imaging was performed in a Zeiss LSM 980 system equipped with a 20X/1NA objective and a GaAsP detector. H2B-GFP embryos injected with *cdh2* mRNA and CAAX-mCherry mRNA in one of the blastomeres at the 2-4 cell stage were mounted dorsally in 1% low-melting agarose (in E3 medium) within grooves formed by a mould with 550 µm-wide ridges. Simultaneous acquisition of the two fluorophores was performed using laser lines 488 nm and 561 nm (laser power, 0.5% for 488 nm and 1% for 561 nm; gain 750 V; dwell time 1.2 µ sec). Images were acquired with an optical zoom of 1.2X or 1.3X every 2 minutes with a z-interval of 2 µm and 2X averaging.

### Cell tracking analysis

The acquired images were converted to .xml/.h5 formats using BigStitcher^66^. To correct for any global movement of the embryo, time registration was performed using nuclei as markers for registration with the precise descriptor based translation invariant registration algorithm. Global optimisation over a range of 5 time points was performed, where each time point was considered as a rigid subunit. The registration information was transferred to the actin/membrane channel and the movies were imported to Mastodon^31^, a Fiji plugin, for cell tracking. Nuclei in the somite or presomitic mesoderm were selected manually and followed over time with the semi-automatic tracker (quality factor 0.5; distance factor 1.65–1.75). Tracks were then manually inspected, and linking errors were corrected. The nuclei coordinates and link details were exported to MATLAB in .csv format for further analysis.

#### Cell velocity measurements

Embryos were mounted with the notochord parallel to either the x or y axis in the image reference frame. The anteroposterior (AP) axis was defined using the coordinates of a straight line drawn along the centre of the notochord at the first time point. The orthogonal in-plane axis was assigned as mediolateral (ML), and the z axis, perpendicular to the image plane, as dorsoventral (DV). Cell velocities were computed as the displacement between consecutive time points divided by the frame interval, and decomposed into their AP, ML and DV components.

#### Quantification of crowding metrics

For nuclear number density calculations, which we defined as the number of nuclei per unit volume, we divided the number of nuclei that was directly available from the tracking data with the volume of the somite obtained from a convex hull (with the nuclear coordinates) using MATLAB. To measure the nearest neighbour distance, the distance from each nucleus to every other nucleus in the somite was measured and the smallest value was taken as the nearest neighbour. These metrics were averaged over all cells in the somite, and each data point in the box plots represents one somite (Fig. S5a, c-h).

### Measurement of extracellular volume fraction

Transgenic embryos with membrane (MA-2xmNeonGreen) and nuclei (H2A-mCherry) markers were dechorionated and oriented dorsally in 1% low-melting agarose (in E3 medium) within grooves formed by a mould with 550 µm-wide ridges. Simultaneous acquisition of the two fluorophores was carried out in a Zeiss 980 system with a 488 nm laser line (laser power 3%; gain 750 V and dwell time 1.2 µ sec) and a 561 nm laser line (laser power 2.5% gain 750 V and dwell time 1.2 µ sec). Images were acquired with an optical zoom of 1.4X, every 30 minutes with a z-interval of 0.8 µm and 2X averaging.

The acquired images were cropped to the region containing somites 3 to 5 and exported as individual images in .tiff and .xml/.h5 format using BigDataViewer^68^. Cropped .xml/.h5 paired datasets were imported to Mastodon, where nuclei belonging to each somite were manually detected and the nuclei coordinates were exported in .csv format. For 3D cell segmentation, the .tiff image stacks were loaded to the PlantSeg Napari plugin^69^. The edges were smoothed with a Gaussian filter (sigma 1) and rescaled to the pixel size of the generic-lighsheet-3D-unet model (voxel size 0.25 × 0.25 × 0.25 µm^3^), which was used for boundary prediction. Watershed segmentation was performed (threshold 0.8; minimum size 100 px) followed by GASP clustering (over/undersegmentation factor 0.6 and minimum size 100 px) for segmenting and refining the segmented objects. The predicted labels were corrected manually in Napari, and exported to MATLAB after retaining the original pixel sizes in .tiff format.

Cell morphometrics (centroid position, volume, surface area, and principal axis lengths) were extracted using the *regionprops3* function in MATLAB. Cells belonging to the somite were identified using nuclei coordinates imported from Mastodon. Extracellular spaces were identified interactively by visualising centroids of segmented labels in each z-slice and selecting labels lacking an internal nucleus. The total extracellular volume fraction for each somite was calculated as the total extracellular volume divided by the total volume within that somite (cell + extracellular spaces). Average cell length was computed for each cell by taking the mean of anteroposterior, mediolateral and dorsoventral cell lengths.

3D surface renderings of segmented cells were generated in MATLAB using a custom script. Each cell’s label mask was Gaussian-smoothed (*σ* = 2 voxels), surfaces were extracted by using the inbuilt MATLAB command, *isosurface*, and the resulting meshes were refined with Taubin smoothing (15 iterations) (Fig. 4g, right). Extracellular space (ECS) was rendered in the same way (*σ* = 1 voxel, 12 iterations) within a 20 µm cubic region of interest centred on each ECS centroid, together with up to eight of the nearest neighbouring cells (Fig. S4a). ECS surfaces were rendered opaque and cell surfaces at 30% opacity, with the view clipped to the region of interest.

### Immunostaining

Embryos were fixed at the required stages using 4% paraformaldehyde in phosphate-buffered saline (PBS) (diluted from 16% paraformaldehyde; Catalog number, 28908 Thermo Scientific) for 30 minutes in room temperature followed by overnight incubation at 4°C. Embryos were permeabilised using 1% Triton X-100 (T8787, Sigma) in PBS (1% PBT) for 3 hours, washes changed every 30 minutes, blocked in 10% Normal Goat Serum (NGS, 005-000-121, Jackson ImmunoResearch) in 0.4% PBT for 3 hours at room temperature, followed by primary antibody incubation (in 1% NGS with 0.4% PBT) for 14-16 hours at 4°C. Embryos were washed 6 times with 1% PBT for 15 minutes, followed by secondary antibody and phalloidin stain incubation for 3 hours at room temperature and further washes in 1% PBT, 7 times for 15 minutes, with the fourth wash being DAPI staining (0.5 µg mL*^-^*^1^ in PBS, 10236276001 Roche). This was followed by post-staining fixation in 4% PFA for 20 minutes at room temperature followed by 3 PBS washes for 5 minutes each.

The following primary and secondary antibodies were used for staining at the specified dilutions: Rabbit anti N-Cadherin (1:100, ab211126 Abcam), Mouse anti E-Cadherin (1:100, 610181 BD) and Rabbit anti-pHH3 (1:200. H0412 Sigma), Alexa Fluor 488 and 594 conjugated goat anti-rabbit (1:500, ab150077, ab150080 Abcam), Alexa Fluor 633 conjugated rabbit anti-mouse (1:500, A-21063 Invitrogen), Alexa Fluor 488 and 568 conjugated Phalloidin labeling probe (1:200, A12379, A12380 Invitrogen).

### Quantification from immunostaining

#### N-cadherin and E-cadherin intensity quantification

Twenty cells with minimal to no overlap were chosen across z slices from a single somite. Membrane intensity was measured in Fiji using the segmented line tool (line width, 3 px) and the values were normalised by dividing by the cytoplasmic intensity of the same cell. The normalised intensities of the twenty cells were averaged, and this mean corresponds to a single data point in the box plot (Fig. 3d-f, Fig. S7c-d,f, Fig. S8c-d).

#### Quantification of pHH3 positive cells

Immunostained embryos were imaged in the light-sheet microscope with a 20X objective and an optical zoom of 1.4X. The acquired images were exported in .xml/.h5 format using BigDataViewer^68^, and opened in Mastodon^31^. pHH3 positive nuclei and total nuclei in the field of view were detected from the pHH3 and DAPI channels respectively using the Detection plugin (Spot radius, 10; Quality threshold, 200 for pHH3 and 20 for DAPI). The percentage of pHH3 positive cells was calculated as the number of pHH3-positive nuclei divided by the total number of nuclei, multiplied by 100.

### Drug treatment

Embryos were treated with 25 µM IWP-L6 (HY-15825, MedChemExpress, 25 mM stock prepared in DMSO) or 100 µM SB-505124 (S4696, Sigma, 50 mM stock prepared in DMSO) prepared in E3 buffer from 80% epiboly until the 18-somite stage, for Wnt and Nodal perturbations respectively.

For inhibiting cell divisions, embryos were treated with a combination of 100 mM Hydroxyurea (H8627, Sigma, 1.2 M stock prepared in water) and 150 µM Aphidicolin (A0781, Sigma, 20 mM stock prepared in DMSO) diluted in E3, from the 3-somite-stage (11.5 hpf) to the 7-somite-stage (13.5 hpf) for live imaging and immunostaining experiments and from the 3-somite-stage to 18-somite-stage for brightfield imaging experiments.

### Embryo injections

Zebrafish embryos were injected using glass capillary needles (World Precision Instruments, 1B100F-6) pulled using a needle puller (P97, Sutter instruments; Heat: 503, Velocity: 70, Time: 45). The injections were carried out using WPI 830 Pneumatic PicoPump (World Precision Instruments). The following morpholinos *cdh2* MO (5’-TCTGTATAAAGAAACCGATAGAGTT-3’), *wnt5b* MO (5’-GTCCTTGGTTCATTCTCACATCCAT-3’), *wnt11* MO (5’-GTTCCTGTATTCTGTCATGTCGCTC-3’) and standard control MO (5’-CCTCTTACCTCAGTTACAATTTATA-3’) were ordered from GeneTools, diluted in RNase free water and the following amounts were injected at the one-cell stage in the cytoplasm - *cdh2* MO: 1 ng, *wnt5b* MO: 2 ng and *wnt11* MO: 0.5 ng.

Plasmids containing *CAAX-mCherry* and *cdh2* coding sequences were obtained from the labs of Mahendra Sonawane and Andrew Oates respectively. The mMessage Machine Transcription kit from Invitrogen (AM1340, AM1344) was used for mRNA synthesis. The *cdh2* mRNA was poly-A tailed using the Poly(A) tailing kit from Invitrogen (AM1350). For unilateral N-cadherin overexpression, 50 pg of *CAAX-mCherry mRNA* and 50 pg of *cdh2 mRNA* were injected in one of the blastomeres at the 2-4 cell stage. For control injections, 50 pg of *CAAX-mCherry* mRNA was injected in one of the blastomeres at the 2-4 cell stage.

### Brightfield imaging

For brightfield imaging, embryos were mounted dorsally in 3% low-melting agarose (in E3 medium) within grooves formed by a mould with 550 µm-wide ridges. Embryos were imaged at the 5-, 10-, 15- and 18-somite stages with the Olympus MVX10 MacroZoom microscope with a 1X objective, 6.3X magnification, and the Olympus DP28 camera (pixel size 3.45 µm by 3.45 µm). Image acquisition and measurement of mediolateral and embryo lengths were performed using the Olympus cellSens Standard software. For the drug treatments, imaging was done in 1% low melting agarose moulds prepared with the drug at concentrations mentioned above, throughout the imaging. For *cdh2* overexpression conditions, embryos which had unilateral expression of CAAX-mCherry, screened using a RFP filter under the MVX10 microscope were chosen for imaging and analysis.

### Statistics

Mediolateral (ML) length stabilisation times were estimated in MATLAB (R2024b; MathWorks), using the built-in smoothdata function for Savitzky–Golay smoothing and fitlm (Statistics and Machine Learning Toolbox) for the linear fits. To calculate the delay between stabilisation and somite formation, somite formation was defined as the first time point at which the posterior boundary of the somite was visible across all z-slices (representing the dorsoventral axis). The start of the analysis corresponded to the time point when S-3 boundaries were first visible in the multiview dataset. For all live light-sheet and confocal analyses, left and right somites were treated as independent samples; N denotes the number of embryos and n the number of somites.

For brightfield imaging and ML length quantification, N denotes the number of independent spawnings and n the number of embryos. Individual dots in the box plots of corresponding brightfield images (Fig.1g,Fig.2i,Fig.4e,Fig.S2b,d,Fig.S8e) represent the mean ML length of somite 3 averaged across the left and right sides. Imaging in the brightfield was started at the 5-somite stage rather than at the time of somite formation for S-3 because of the difficulty in clearly identifying lateral boundaries in the brightfield images at the 3-somite-stage.

For N-Cadherin and E-Cadherin intensity quantification, N denotes the number of independent spawnings and n the number of embryos. Each data point is an average of 20 cells from a single somite (Fig.3d-f,Fig.S7c-d,f,Fig.S8c-d).

For unpaired comparisons (figs 1g, 2i, 4c, e, S2b,d,g-i, S6c-f, S7c,f and S8c-e,h), the normality of each group was assessed with the Shapiro–Wilk test. Welch’s *t*-test was used if both groups were normally distributed, and the Mann–Whitney *U* test otherwise. ML and embryo lengths were compared between conditions separately at each developmental stage (figs 1g, 2i, 4c, e, S2b,d, S8e,h).

For paired data, normality was assessed on the paired differences, and a paired t-test or Wilcoxon signed-rank test was used; (Fig.3e,Fig.S4b-e) for more than two time points, a repeated-measures ANOVA or Friedman test was used, followed by pairwise paired tests (Fig.3d,Fig.S5a,c,g-h). All pairwise p-values were corrected for multiple comparisons using the Holm–Bonferroni method.

For paired data correlation analyses, we used the repeated-measures correlation coefficient, *r_rm_*^70^. Each embryo’s average across time points was subtracted from its individual values to remove baseline differences between embryos; *r_rm_* is the Pearson correlation of these adjusted values pooled across embryos (Fig.2d,Fig.S5d, Fig.3f). For unpaired data, we used the Pearson correlation coefficient (Fig.S7d), *r*. Correlation plots show *r* or *r_rm_* with its 95% confidence interval.

All confidence intervals are 95%. For means (e.g. stabilisation time), they were calculated as mean *± t* × SEM, where *t* is taken from the *t*-distribution with *n -* 1 degrees of freedom to account for small sample sizes (*n*, number of embryos). For correlation coefficients, they were calculated using the Fisher *z*-transformation, with Standard Error 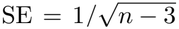 for Pearson correlations, (*n*, number of independent data points) and 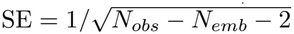 for repeated-measures correlations (*N_obs_*, number of observations; *N_emb_*, number of embryos).

## Acknowledgments

SRN acknowledges financial support from the Department of Atomic Energy (DAE), Government of India (Project Identification no. RTI4003, DAE OM no. 1303/2/2019/R&D-II/DAE/2079 dated 11.02.2020), the Max Planck Society Partner Group program (M.PG.A MOZG0010) and the Science and Engineering Research Board Start-up Research Grant (SRG/2023/001716). We acknowledge Kalidas Kohale, Siddhesh Thorat and their team for the maintenance of the fish facility, and Boby KV for maintenance of the imaging facility. We thank Heisenberg lab, Oates lab, Patra lab, Campas lab, MPI-CBG fish facility and Sonawane lab for sharing various plasmids, transgenic lines and reagents to help set up our new lab; Ankitkumar Vishwakumar for his help in setting up the Multiview Deconvolution analysis pipeline; Martin Weigert and Vincenzo Schimmenti for insightful tips on image analysis; Neelanshi Jain for standardizing some immunostaining steps while being a summer trainee in the lab; Naganathan lab members for consistent input throughout the project; Mahendra Sonawane, Maithreyi Narasimha and Ullas Kolthur-Seetharam for insightful discussions and for refining interpretation of our results; CP Heisenberg, Andrew Oates, Stephan Grill, K Vijay Kumar, Siddhartha Bardhan and all Naganathan lab members for critical comments on the manuscript.

## Data availability

The data that support the findings of this study are available from the corresponding author upon reasonable request.

## Code availability

All custom-developed image analysis codes are available at GitHub https://github.com/swethan139/CE_Stop

## Contributions

S.N., M.P. and S.R.N. designed experiments, analysed data and wrote the paper. S.N. performed the experiments.

## Supplementary Figures

**Figure S1:**
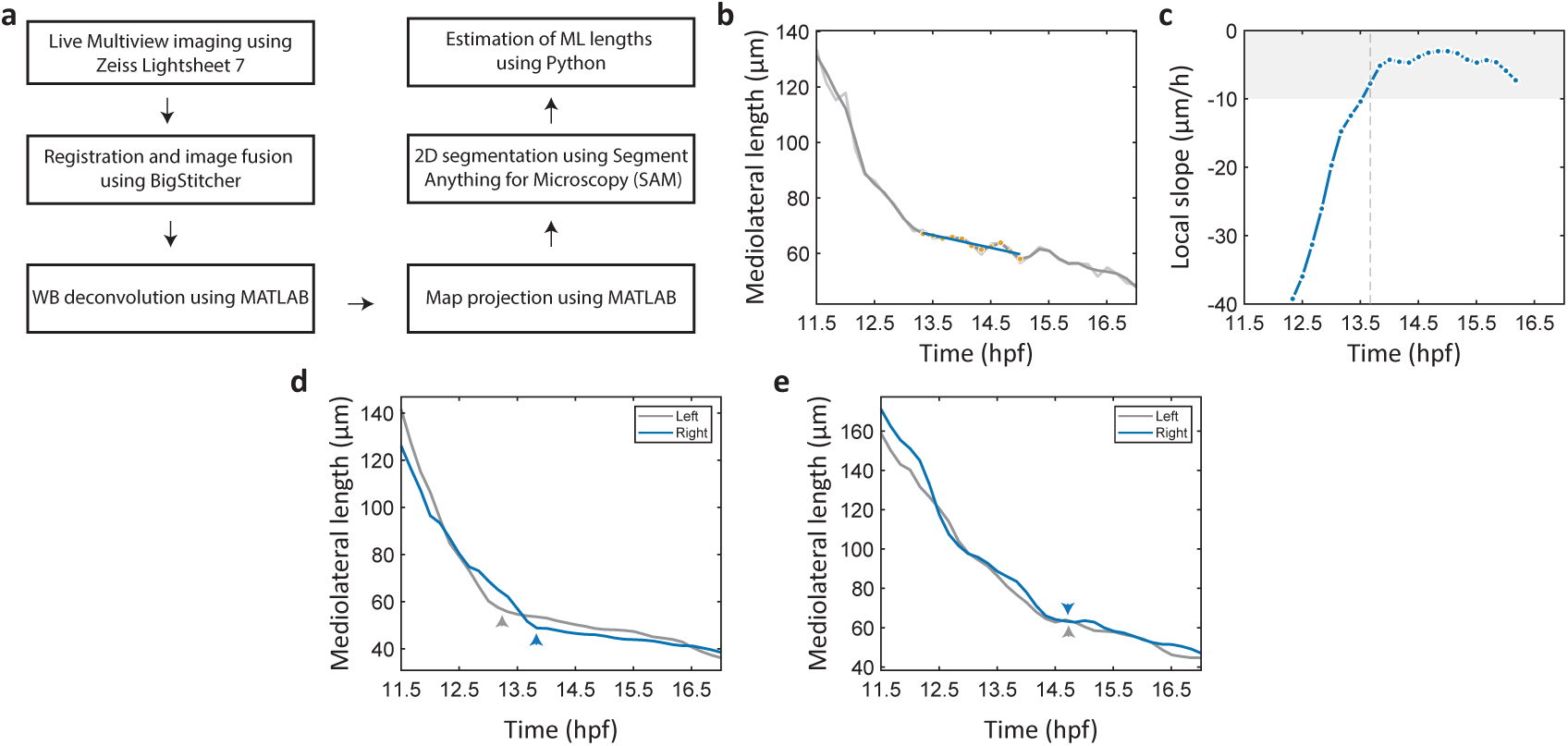
Multiview light-sheet data analysis. **a)** Flowchart of data acquisition and the analysis pipeline for measurement of mediolateral (ML) lengths from multiview light-sheet movies. **b)** Representative graph of ML length over time showing a first degree polynomial fit (blue solid line) for a window of 100 minutes (orange data points). The fit was performed sequentially over the entire data range. Light gray line, raw data; solid gray line, smoothed data. **c)** Slope obtained from the sequential polynomial fit over time. Gray shaded region indicates the 10 µm/h threshold. Vertical dashed line indicates the first time point when the slope crosses the threshold. **d,e)** Representative graphs of comparison of the mediolateral (ML) length between the left (gray) and right (blue) presomitic mesoderm over time in the S-7 region (d), where the ML length stabilises earlier on one side compared to the contralateral side, and the S-12 region (e), where the ML length stabilises symmetrically on both sides. Both regions are from the same embryo. hpf, hours post fertilisation.

**Figure S2:**
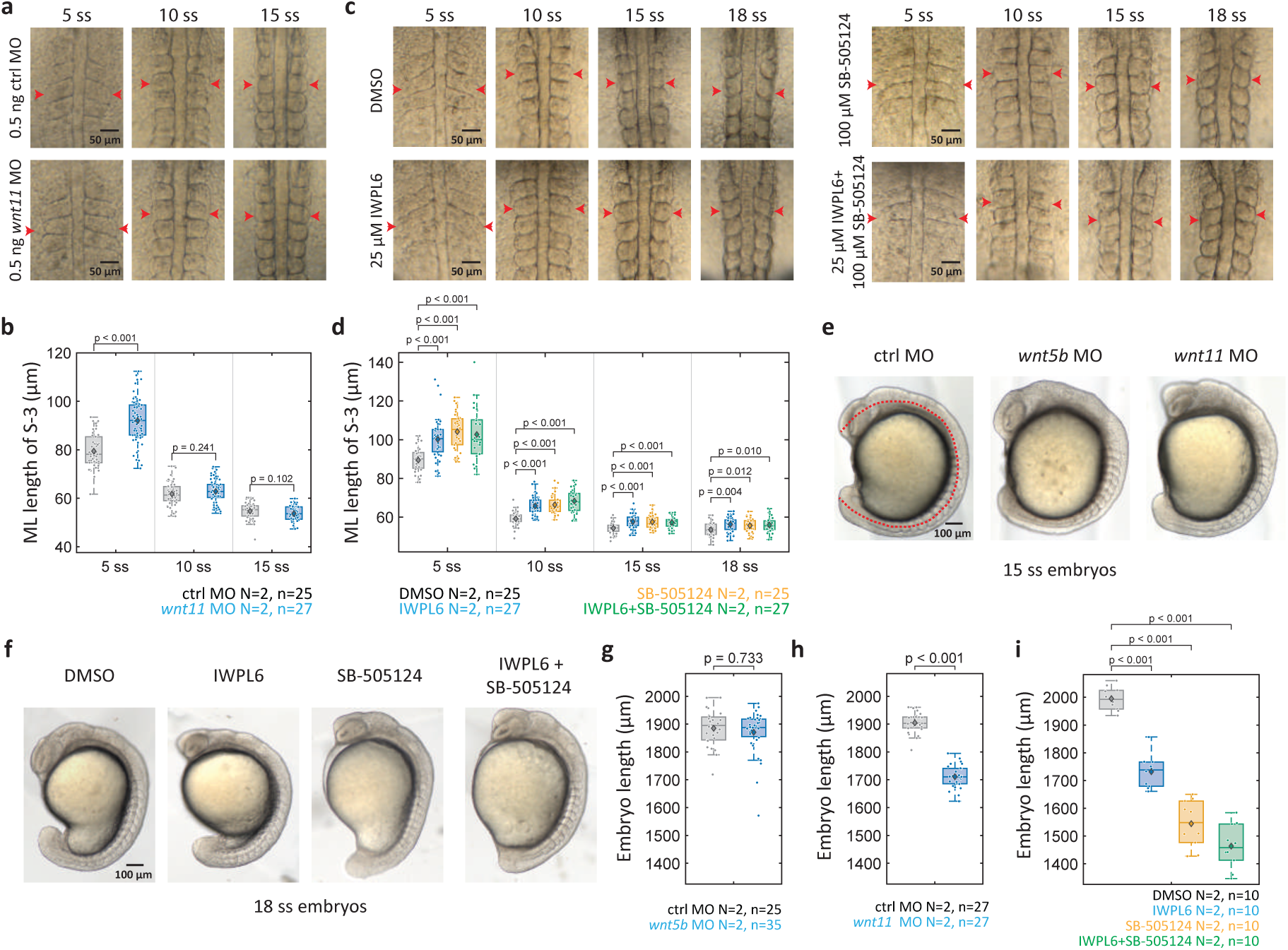
Wnt/PCP and Nodal signalling perturbations. **a), c)** Representative images for indicated conditions at 5, 10, 15 and 18 somite stages (ss). Red arrow head in all panels point to the third somite. **b), d)** Mediolateral length of somite 3 (S-3) at respective somite stages. **e), f)** Lateral view of embryos for the different conditions at indicated somite stages. Red curved line indicated in control MO condition (in e panel) shows measurement of embryo length. DMSO, control for drug treatments; MO, morpholino. **g),h)** Embryo length for the indicated conditions measured at the 15 ss. **i)** Embryo length for the indicated conditions measured at the 18 ss. In all cases, N represents number of independent spawnings and n represents number of embryos.

**Figure S3:**
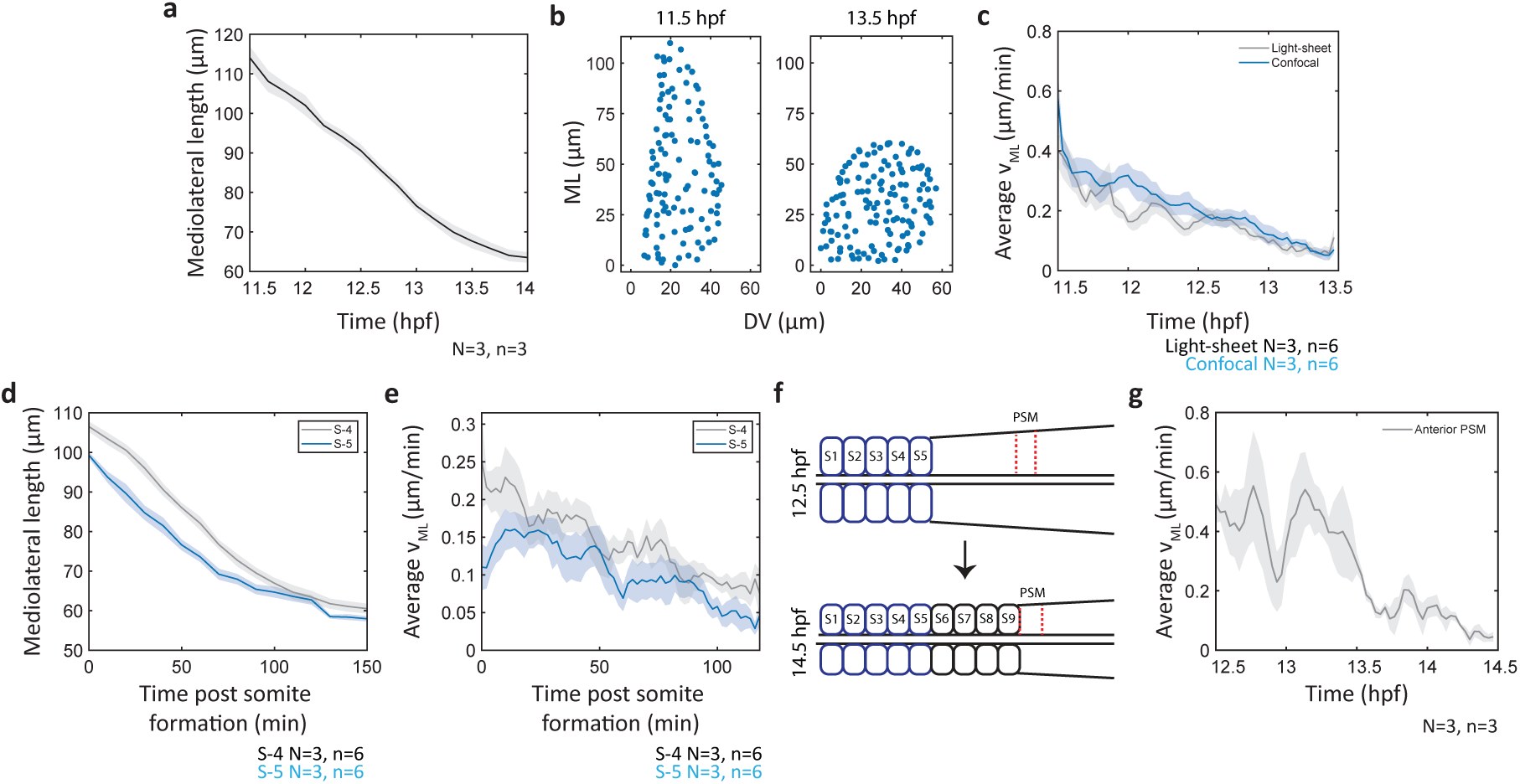
Convergence velocities decrease over time. **a)** Mediolateral length of somite 3 over time measured from time-lapse movies acquired using the single-view light-sheet microscope. **b)** Scatter plot of nuclei within somite 3 at 11.5 hours post fertilisation (hpf) and 13.5 hpf showing convergence in the mediolateral (ML) direction and extension in the dorsoventral (DV) direction. **c)** Comparison of average mediolateral flow velocity (*v_ML_*) between light-sheet and confocal movies for all cells within somite 3. **d,e)** Mediolateral (ML) length and average *v_ML_* of all cells in S-4 (gray) and S-5 (blue) over time. 0 min corresponds to the formation of respective somites: 12 hpf for S-4 and 12.5 hpf for S-5. **f)** Schematic of analysis region (red) in the presomitic mesoderm (PSM) at 12.5 hpf and 14.5 hpf. **g)** Average *v_ML_* over time for the analysed region in the PSM.

**Figure S4:**
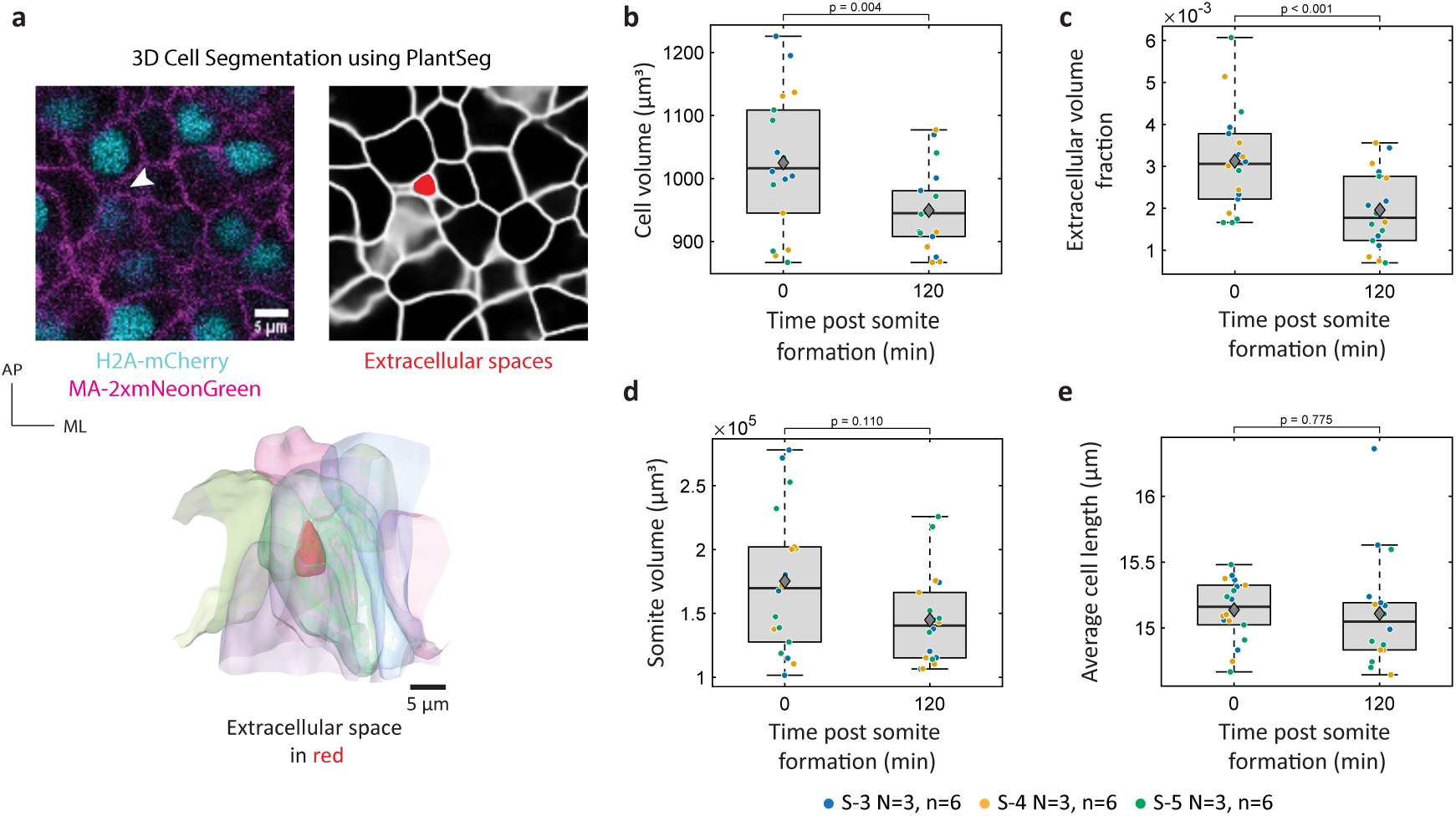
Measurements from 3D cell segmentation. **a)** Representative image (left) of a region within somite 3 at 13.5 hours post fertilisation (hpf). Representative extracellular space (white arrowhead in left image; red shaded area in the segmented right image) identified after 3D cell segmentation (right). 3D rendering of the same extracellular space (red), with neighbouring cells shown as translucent surfaces, generated from MATLAB (bottom). **b-e)** Cell volume, extracellular volume fraction, somite volume and average cell length measured over time for somites 3 (blue), 4 (orange) and 5 (green). 0 min corresponds to the formation of respective somites: 11.5 hpf for S-3, 12 hpf for S-4 and 12.5 hpf for S-5.

**Figure S5:**
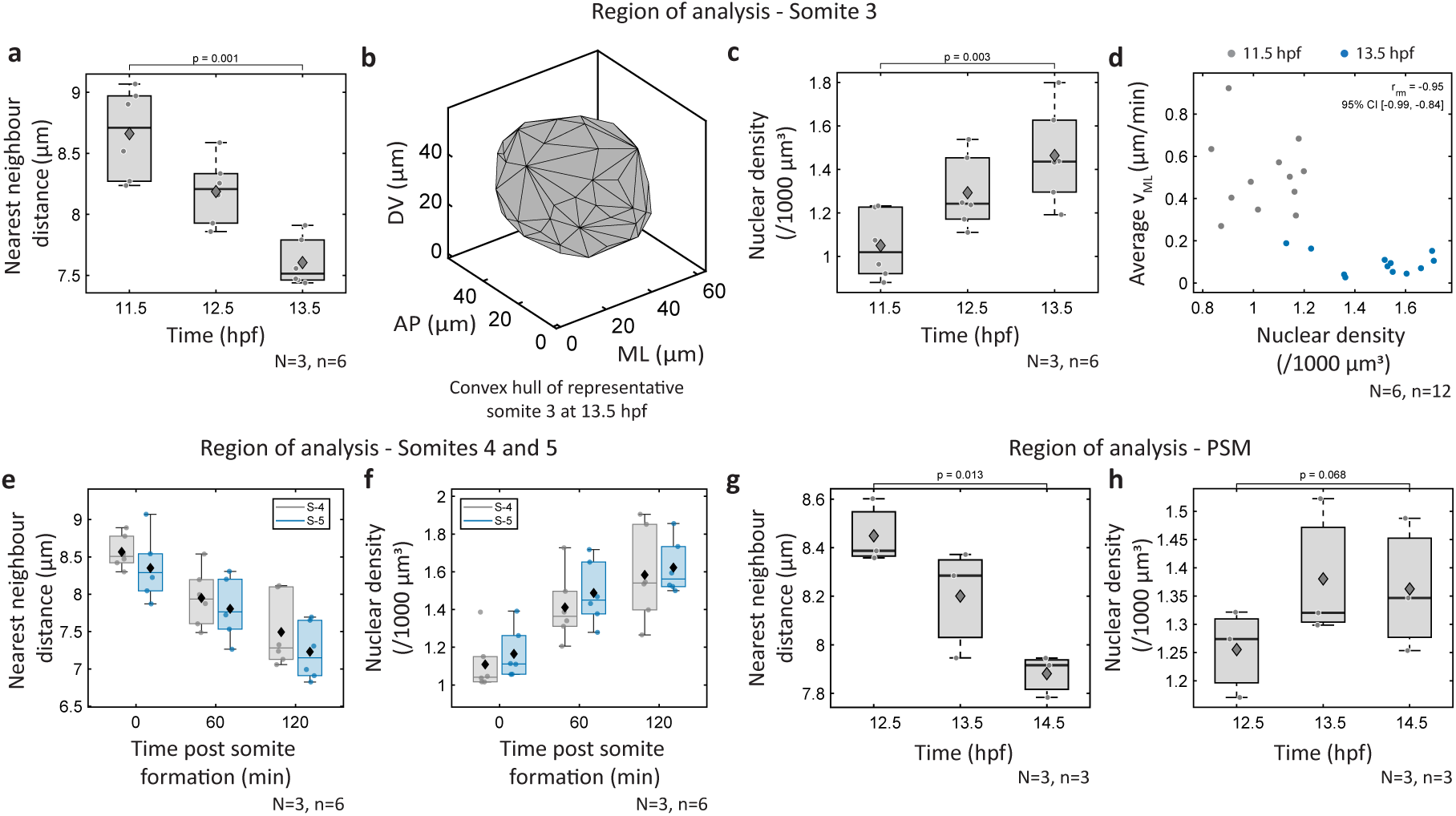
Nuclear density increases as convergence flows slow down. **a)** Nearest neighbour distance computed from nuclei positions at three distinct time points in somite 3 as convergence proceeds. **b)** A representative 3D convex hull of somite 3 at 13.5 hpf. **c)** Nuclear density measurements computed at the three time points. **d)** Correlation between nuclear density and average mediolateral flow velocity (*v_ML_*), Dots represent individual somites; *r_rm_*, repeated measures correlation. **e)** Nearest neighbour distance computed from nuclei positions within somites 4 and 5 at three time points. **f)** Corresponding measurements of nuclear density within somites 4 and 5. 0 min corresponds to the formation of respective somites: 12 hpf for S-4 and 12.5 hpf for S-5 in panels e-f. **g-h)** Nearest neighbour distance and nuclear density over time for the analysed region in the PSM.

**Figure S6:**
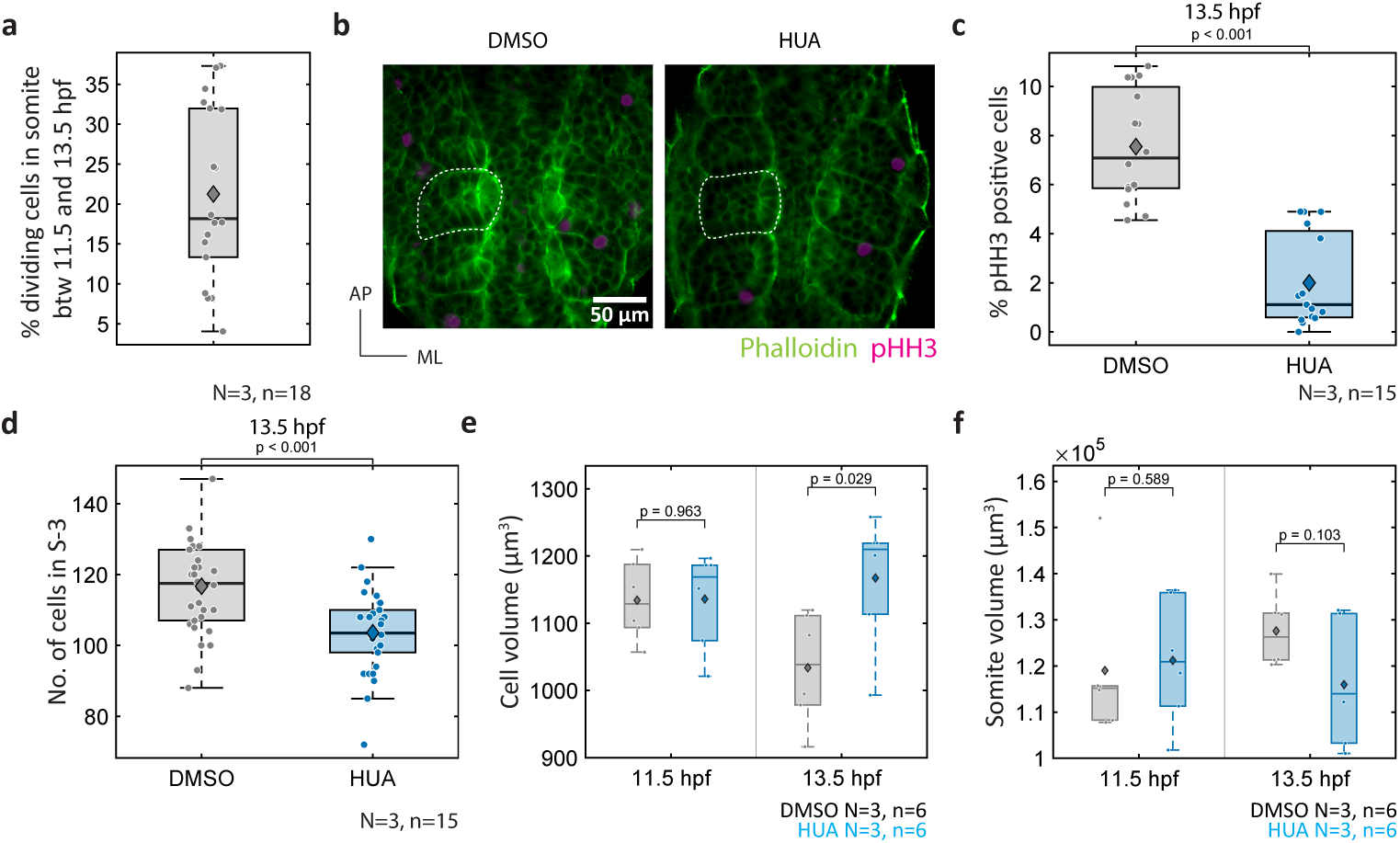
Cellular-scale measurements after blocking cell division. **a)** Percentage of dividing cells within somite 3 between 11.5 hours post fertilisation (hpf) and 13.5 hpf, determined directly through tracking of all nuclei. **b)** Representative image (dorsal view) of an embryo stained with phalloidin that marks actin filaments serving as a proxy for membrane and pHH3, which marks phosphorylated histone 3, indicating the M phase of the cell cycle. Images shown for DMSO control (left) and embryos treated with a cocktail of hydroxyurea and aphidicolin (HUA) to block cell divisions (right), white outline marks the boundary of somite 3 **c)** Percentage pHH3 positive cells compared between DMSO and HUA treatment condition at 13.5 hpf. **d)** Number of cells in somite 3 compared between DMSO control and HUA treatment condition at 13.5 hpf. **e), f)** Comparison of cell volume and somite volume for respective conditions at the indicated time points.

**Figure S7:**
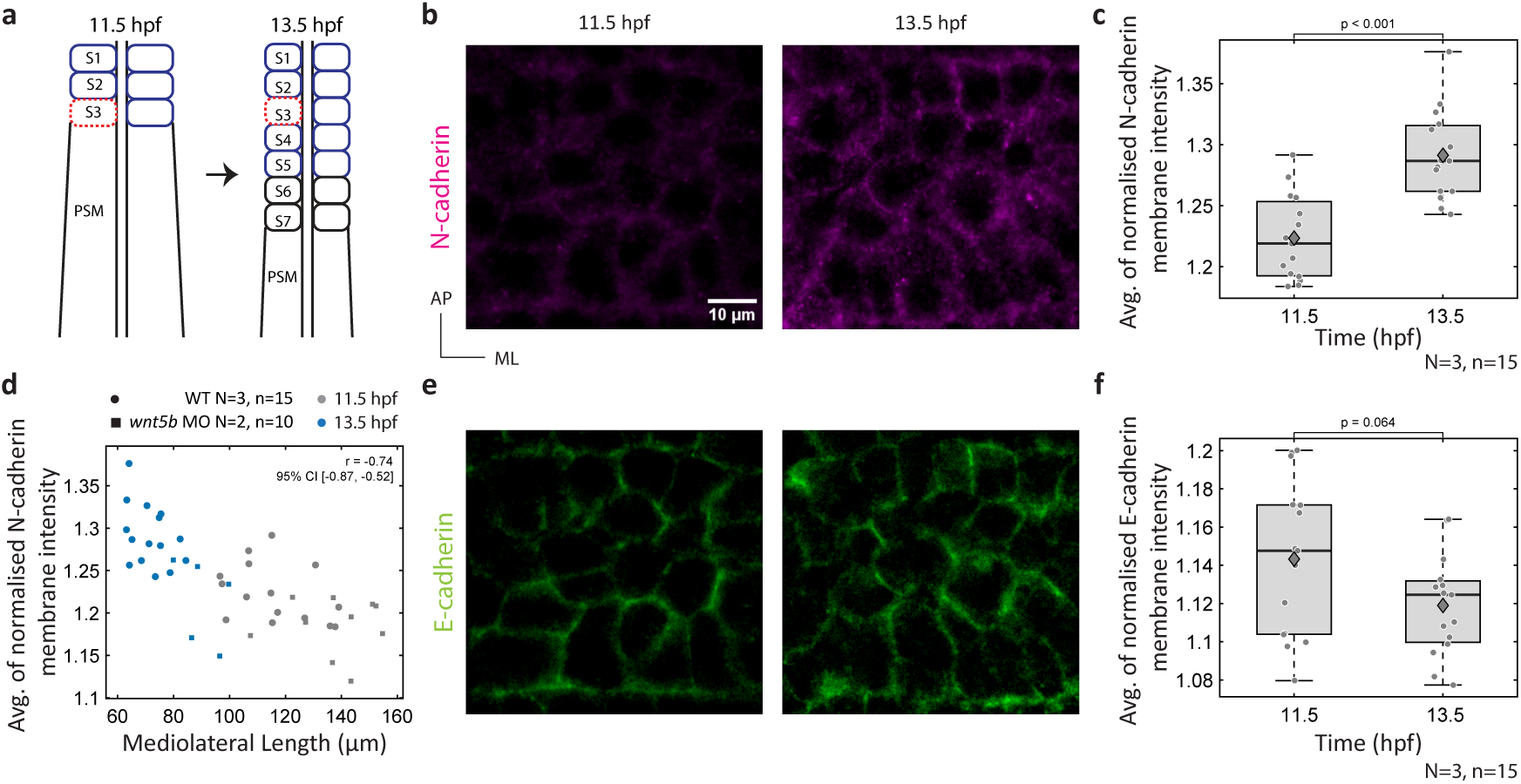
Endogenous N-cadherin, but not E-cadherin, increases at the membrane. **a)** Schematic of analysis region (somite 3) over time. **b), e)** Representative images of N-cadherin and E-cadherin immunostained embryos at 11.5 hours post fertilisation (hpf) and 13.5 hpf showing a small region within somite 3. Images are shown at the same brightness and contrast. **c), f)** Average of normalised N-cadherin and E-cadherin intensity at cell membranes within somite 3. Dots in the box plot represent individual embryos; Solid horizontal line, median; diamond marker, mean. **d)** Correlation between normalised N-cadherin intensity and the mediolateral length of somites. Dots represent individual embryos; r, Pearson’s correlation coefficient.

**Figure S8:**
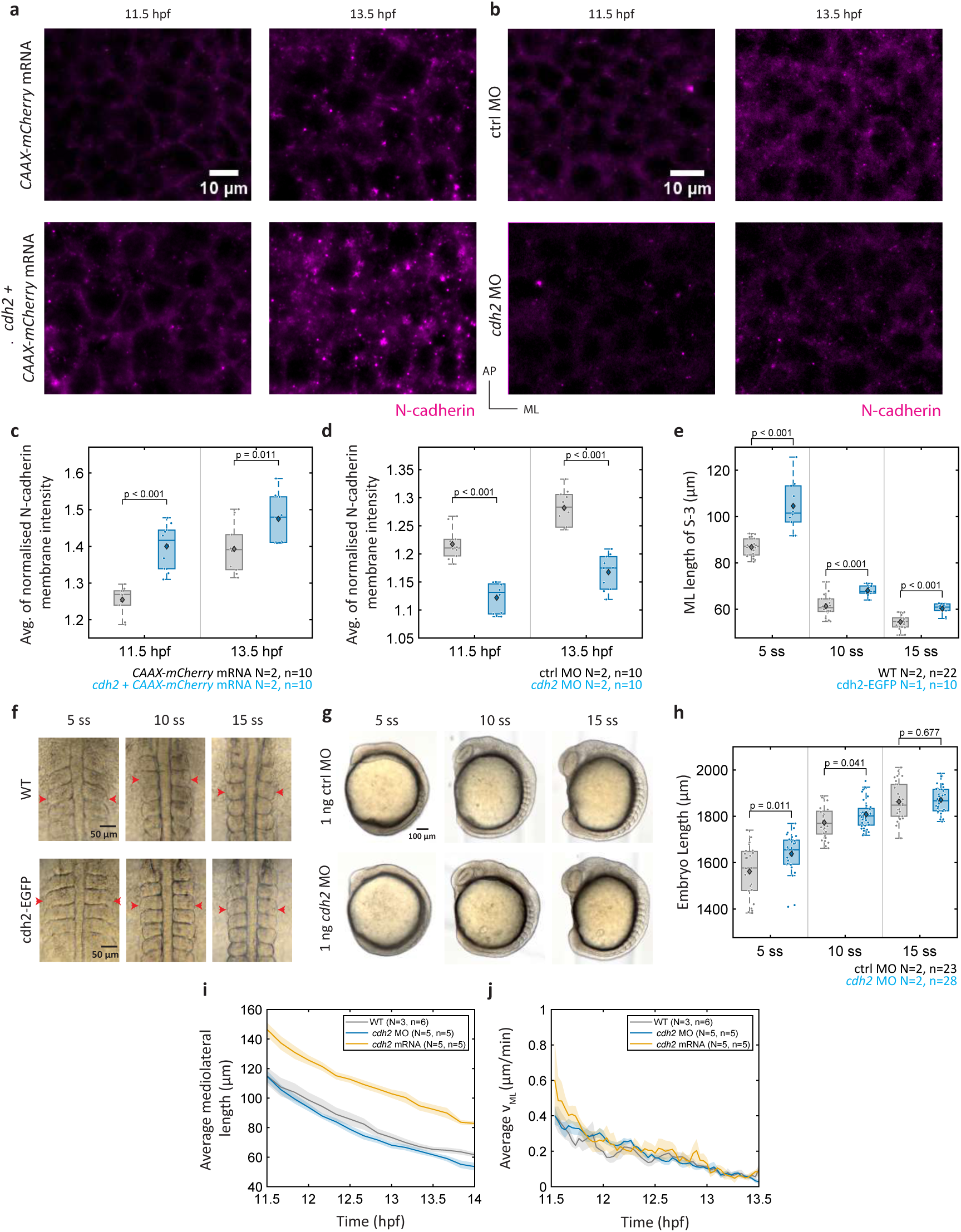
Cadherin levels in perturbed conditions. **a), b)** Representative images of N-cadherin immunostained embryos at 11.5 hours post fertilisation (hpf) and 13.5 hpf showing a small region within somite 3 for indicated conditions. MO, morpholino. Images are shown at the same brightness and contrast. **c), d)** Average normalised N-cadherin membrane intensity for indicated conditions. Dots in the box plot represent individual embryos; Solid horizontal line, median; diamond marker, mean. **e)** Comparison of mediolateral (ML) length of somite 3 (S-3) between wild type and the cdh2:cdh2-eGFP transgenic line at the indicated somite stages. **f)** Representative brightfield images of wild type (WT) and cdh2:cdh2-EGFP transgenic line at the 5 somite stage (ss), 10 ss and 15 ss. Red arrowhead marks somite 3. **g)** Representative brightfield images (lateral view) of control and *cdh2* morphants at the 5 ss, 10 ss and 15 ss. **h)** Embryo length for the control and *cdh2* morphants at the 5 ss, 10 ss and 15 ss; N, number of clutches; n, number of embryos **i,j)** Mediolateral length (i) and the average mediolateral velocity (j) over time for somite 3 in wild type, *cdh2* MO and *cdh2* mRNA overexpressed conditions from live light-sheet or confocal imaging; shaded error bars, standard error of the mean; N, number of embryos; n, number of somites.

**Figure S9:**
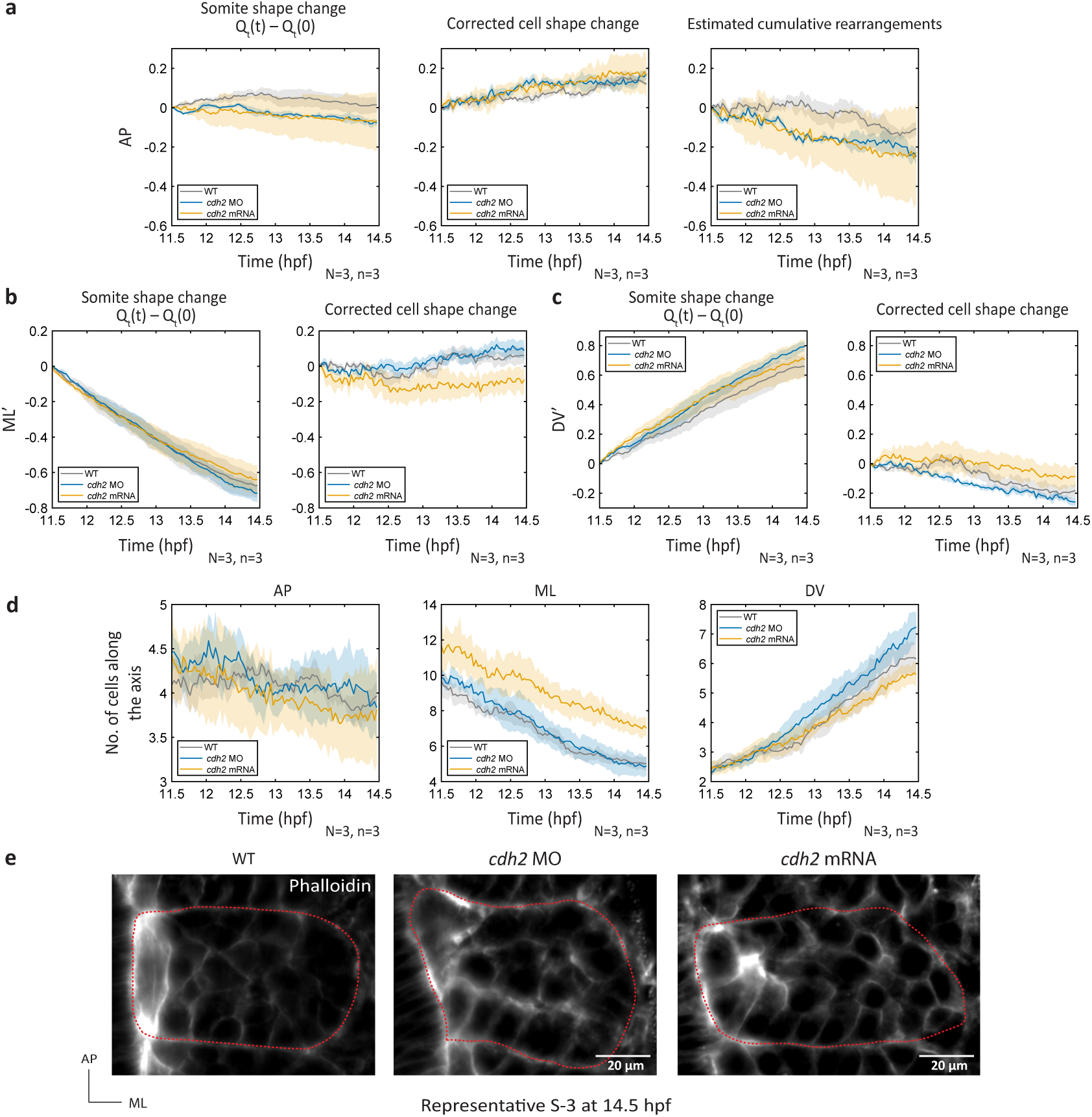
N-Cadherin levels influence the extent of rearrangements. Analysis was performed for somite 3 from its formation (11.5 hpf) until 14.5 hpf for wild type (gray), *cdh2* morpholino (MO) (blue) and the injected side of *cdh2* overexpressing embryos (orange). Tissue-scale rotations (in AP, ML*^’^*, DV*^’^*) observed in the somite with respect to the notochord have been taken into consideration. **a)** Along AP: somite shape change *Q_t_*(*t*) − *Q_t_*(0) (left), corrected cell shape change (middle) and the contribution of rearrangements to somite shape (right). **b, c)** Somite shape change (left) and corrected cell shape change (right) along ML*^’^* (b) and DV*^’^* (c). **d)** Estimated number of cells along the AP, ML and DV axes given by the somite length along the axis divided by the average cell length along the same axis (see supplementary note for detailed description). **e)** Representative images of phalloidin-stained somite 3 at 14.5 hpf for the indicated conditions. Red dotted line, outline of the somite. In a-d, N, number of embryos; n, number of somites; shaded error bars, standard error of the mean.

## Supplementary Movies

**Supplementary Video 1**

Multiview light-sheet imaging and map projection enabled visualisation and analysis of tissue convergence dynamics along the anteroposterior axis. Multiview light-sheet acquisitions were fused, deconvolved and map-projected. For each time point, a single z-slice from the map-projected volume is shown for an actin marker, Utr-GFP (top) and nuclear marker, H2A-mCherry (bottom). Images were acquired every 10 min, and are played at 4 frames per second in the movie. Anterior is to the left and posterior is to the right.

**Supplementary Video 2**

Time-lapse imaging of anterior somites at high temporal resolution for cell tracking. Representative z-slice from an embryo expressing the actin marker, Utr-GFP (left) and the nuclear marker, H2A-mCherry (centre). Merged representation of the two channels is shown on the right. The white outline at 170-178 min marks somite 3. Images were acquired every 2 min, and are played at 10 frames per second in the movie. Anterior is to the left and posterior is to the right.

**Supplementary Video 3**

Visualisation of tracked cells from Mastodon. Representative z-slice showing cells tracked in a single somite using Mastodon with nuclear marker, H2A-mCherry shown here (left). A 3D rendering of the same tracks using Blender is depicted (right). The notochord is at the bottom. Tracking was performed on images acquired every 2 min, and the movie is played at 10 frames per second. Anterior is to the right and posterior is to the left.

**Supplementary Video 4**

Time-lapse imaging of the presomitic mesoderm at high temporal resolution for cell tracking. Representative z-slice from an embryo expressing the actin marker, Utr-GFP (left) and the nuclear marker, H2A-mCherry (centre). Merged representation of the two channels is shown on the right. Images were acquired every 2 min, and are played at 10 frames per second in the movie. Anterior is to the left and posterior is to the right.

**Supplementary Video 5**

Light-sheet imaging of *cdh2* morphants for analysing cellular behaviours. Representative z-slice from a *cdh2* morphant expressing the actin marker, Utr-GFP (left) and the nuclear marker, H2A-mCherry (centre). Merged representation of the two channels is shown on the right. The white outline at 170-178 min marks somite 3. Images were acquired every 2 min, and are played at 10 frames per second in the movie. Anterior is to the left and posterior is to the right.

**Supplementary Video 6**

Confocal imaging of an embryo with unilateral overexpression of *cdh2* mRNA for analysing cellular behaviours. Representative z-slice of a *cdh2* overexpressed embryo expressing the membrane marker, CAAX-mCherry (left) and the nuclear marker, H2A-GFP (centre). Merged representation of the two channels is shown on the right. In each panel, the injected half of the embryo is on the left and the uninjected half on the right. The white outline at 170–178 min marks somite 3. Images were acquired every 2 min, and are played at 10 frames per second in the movie. Anterior is to the top and posterior is to the bottom.

## References

1. Williams, M. L. & Solnica-Krezel, L. in Current Topics in Developmental Biology 377–407 (Elsevier, 2020). isbn: 978-0-12-812798-8.

2. Sutherland, A., Keller, R. & Lesko, A. Convergent Extension in Mammalian Morphogenesis. Semin. Cell Dev. Biol. 100, 199–211. issn: 10849521 (2020).

3. Keller, R. & Sutherland, A. Convergent Extension in the Amphibian, Xenopus Laevis. Curr. Top. Dev. Biol. 136, 271–317. issn: 0070-2153 (2020).

4. Sun, Z. et al. Basolateral Protrusion and Apical Contraction Cooperatively Drive Drosophila Germ-Band Extension. Nat. Cell Biol. 19, 375–383. issn: 1465-7392, 1476-4679 (2017).

5. Munro, E. M. & Odell, G. Morphogenetic Pattern Formation during Ascidian Notochord Formation Is Regulative and Highly Robust. Development 129, 1–12. issn: 1477-9129, 0950-1991 (2002).

6. Glickman, N. S., Kimmel, C. B., Jones, M. A. & Adams, R. J. Shaping the Zebrafish Notochord. Development 130, 873–887. issn: 09501991, 14779129 (2003).

7. Keys, D. N., Levine, M., Harland, R. M. & Wallingford, J. B. Control of Intercalation Is Cell-Autonomous in the Notochord of Ciona Intestinalis. Dev. Biol. 246, 329–340. issn: 00121606 (2002).

8. Williams, M., Yen, W., Lu, X. & Sutherland, A. Distinct Apical and Basolateral Mechanisms Drive Planar Cell Polarity-Dependent Convergent Extension of the Mouse Neural Plate. Dev. Cell 29, 34–46. issn: 15345807 (2014).

9. Wallingford, J. B. & Harland, R. M. Neural Tube Closure Requires Dishevelled-Dependent Convergent Extension of the Midline. Development 129, 5815–5825. issn: 1477-9129, 0950-1991 (2002).

10. Ybot-Gonzalez, P. et al. Convergent Extension, Planar-Cell-Polarity Signalling and Initiation of Mouse Neural Tube Closure. Development 134, 789–799. issn: 1477-9129, 0950-1991 (2007).

11. Lienkamp, S. S. et al. Vertebrate Kidney Tubules Elongate Using a Planar Cell Polarity–Dependent, Rosette-Based Mechanism of Convergent Extension. Nat. Genet. 44, 1382–1387. issn: 1061-4036, 1546-1718 (2012).

12. Chacon-Heszele, M. F., Ren, D., Reynolds, A. B., Chi, F. & Chen, P. Regulation of Cochlear Convergent Extension by the Vertebrate Planar Cell Polarity Pathway Is Dependent on P120-Catenin. Development 139, 968–978. issn: 1477-9129, 0950-1991 (2012).

13. Kim, S. et al. Convergence and Extrusion Are Required for Normal Fusion of the Mammalian Secondary Palate. PLoS Biol. 13. issn: 1544-9173 (2015).

14. Du, W., Bhojwani, A. & Hu, J. K. FACEts of Mechanical Regulation in the Morphogenesis of Craniofacial Structures. Int. J. Oral Sci. 13, 4. issn: 1674-2818, 2049-3169 (2021).

15. Shook, D. R., Kasprowicz, E. M., Davidson, L. A. & Keller, R. Large, Long Range Tensile Forces Drive Convergence during Xenopus Blastopore Closure and Body Axis Elongation. eLife 7:e26944 (2018).

16. Keller, R., Shook, D. & Skoglund, P. The Forces That Shape Embryos: Physical Aspects of Convergent Extension by Cell Intercalation. Phys. Biol. 5, 015007. issn: 1478-3975 (2008).

17. Weng, S., Hayashi, M., Inoue, Y. & Wallingford, J. B. Planar Polarized Force Propagation Integrates Cell Behavior with Tissue Shaping during Convergent Extension. Curr. Biol. 35, 1–10.e3. issn: 09609822 (2025).

18. Weng, S., Huebner, R. J. & Wallingford, J. B. Convergent Extension Requires Adhesion-Dependent Biomechanical Integration of Cell Crawling and Junction Contraction. Cell Rep. 39, 110666 (2022).

19. Kong, D., Wolf, F. & Großhans, J. Forces Directing Germ-Band Extension in Drosophila Embryos. Mech. Dev. 144, 11–22. issn: 09254773 (2017).

20. Zhu, T., Zhu, H. & O’Shaughnessy, B. Drosophila Germ Band Extension: A Two-State Reshaping Mechanism 2026.

21. Roszko, I., Sawada, A. & Solnica-Krezel, L. Regulation of Convergence and Extension Movements during Vertebrate Gastrulation by the Wnt/PCP Pathway. Semin. Cell Dev. Biol. 20, 986–997. issn: 10849521 (2009).

22. Steventon, B. et al. Species-Specific Contribution of Volumetric Growth and Tissue Convergence to Posterior Body Elongation in Vertebrates. Development 143, 1732–1741. issn: 0950-1991, 1477-9129 (2016).

23. Sepich, D. S., Calmelet, C., Kiskowski, M. & Solnica-Krezel, L. Initiation of Convergence and Extension Movements of Lateral Mesoderm during Zebrafish Gastrulation. Dev. Dyn. 234, 279–292. issn: 1058-8388, 1097-0177 (2005).

24. Solnica-Krezel, L. Conserved Patterns of Cell Movements during Vertebrate Gastrulation. Curr. Biol. 15, R213–R228. issn: 09609822 (2005).

25. Yin, C., Kiskowski, M., Pouille, P.-A., Farge, E. & Solnica-Krezel, L. Cooperation of Polarized Cell Intercalations Drives Convergence and Extension of Presomitic Mesoderm during Zebrafish Gastrulation. J. Cell Biol. 180, 221–232. issn: 1540-8140, 0021-9525 (2008).

26. Solnica-Krezel, L. et al. Mutations Affecting Cell Fates and Cellular Rearrangements during Gastrulation in Zebrafish. Development 123, 67–80 (1996).

27. Sepich, D. S. et al. Role of the Zebrafish Trilobite Locus in Gastrulation Movements of Convergence and Extension. genesis 27, 159–173. issn: 1526-954X, 1526-968X (2000).

28. Naganathan, S. R., Popovic, M. & Oates, A. C. Left–Right Symmetry of Zebrafish Embryos Requires Somite Surface Tension. Nature 605, 516–521 (2022).

29. Archit, A. et al. Segment Anything for Microscopy. Nat. Methods 22, 579–591. issn: 1548-7091, 1548-7105 (2025).

30. Williams, M. L. & Solnica-Krezel, L. Nodal and Planar Cell Polarity Signaling Cooperate to Regulate Zebrafish Convergence and Extension Gastrulation Movements. eLife 9:e54445. issn: 2050-084X (2020).

31. Girstmair, J. et al. Mastodon: The Command Center for Large-Scale Lineage-Tracing Microscopy Datasets. Development 153 (2026).

32. Lawson-Keister, E. & Manning, M. L. Jamming and Arrest of Cell Motion in Biological Tissues. Curr. Opin. Cell Biol. 72, 146–155. issn: 09550674 (2021).

33. Gamboa Castro, M., Leggett, S. E. & Wong, I. Y. Clustering and Jamming in Epithelial– Mesenchymal Co-Cultures. Soft Matter 12, 8327–8337. issn: 1744-683X, 1744-6848 (2016).

34. Henkes, S., Fily, Y. & Marchetti, M. C. Active Jamming: Self-Propelled Soft Particles at High Density. *Phys*. Rev. E 84, 040301. issn: 1539-3755, 1550-2376 (2011).

35. Rustarazo-Calvo, L. et al. Adhesion-Driven Rigidity Transition Decoupled from Density-Driven Jamming Triggers Epithelial Organization in Embryonic Tissues. Nat. Phys. 22, 941–953. issn: 1745-2473, 1745-2481 (2026).

36. Petridou, N. I., Corominas-Murtra, B., Heisenberg, C.-P. & Hannezo, E. Rigidity Percolation Uncovers a Structural Basis for Embryonic Tissue Phase Transitions. Cell, S0092867421001677. issn: 00928674 (2021).

37. Ilina, O. et al. Cell–Cell Adhesion and 3D Matrix Confinement Determine Jamming Transitions in Breast Cancer Invasion. Nat. Cell Biol. 22, 1103–1115. issn: 1465-7392, 1476-4679 (2020).

38. Garcia, S. et al. Physics of Active Jamming during Collective Cellular Motion in a Monolayer. Proc. Natl. Acad. Sci. 112, 15314–15319. issn: 0027-8424, 1091-6490 (2015).

39. Lele, Z. et al. Parachute/n-Cadherin Is Required for Morphogenesis and Maintained Integrity of the Zebrafish Neural Tube. Development 129, 3281–3294 (2002).

40. Warga, R. M. & Kane, D. A. A Role for N-Cadherin in Mesodermal Morphogenesis during Gastrulation. Dev. Biol. 310, 211–225. issn: 00121606 (2007).

41. Etournay, R. et al. Interplay of Cell Dynamics and Epithelial Tension during Morphogenesis of the Drosophila Pupal Wing. Elife 4, e07090 (2015).

42. Mongera, A. et al. A Fluid-to-Solid Jamming Transition Underlies Vertebrate Body Axis Elongation. Nature 561, 401–405. issn: 0028-0836, 1476-4687 (2018).

43. Genuth, M. A. et al. A Cadherin-Integrin–ECM Code for Presomitic Mesoderm Fluidity. Development 152, dev204874. issn: 0950-1991, 1477-9129 (2025).

44. Farhadifar, R., Röper, J.-C., Aigouy, B., Eaton, S. & Jülicher, F. The Influence of Cell Mechanics, Cell-Cell Interactions, and Proliferation on Epithelial Packing. Curr. Biol. 17, 2095–2104. issn: 09609822 (2007).

45. Bi, D., Lopez, J. H., Schwarz, J. M. & Manning, M. L. A Density-Independent Rigidity Transition in Biological Tissues. Nat. Phys. 11, 1074–1079. issn: 1745-2473, 1745-2481 (2015).

46. Merkel, M. & Manning, M. L. A Geometrically Controlled Rigidity Transition in a Model for Confluent 3D Tissues. New J. Phys. 20, 022002. issn: 1367-2630 (2018).

47. Nguyen, A. Q., Bera, P. K., Notbohm, J. & Bi, D. Cell-Cell Adhesion as a Double-Edged Sword in Tissue Fluidity 2026. arXiv: 2603.04170 [physics.bio-ph].

48. Huebner, R. J. & Wallingford, J. B. Dishevelled Controls Bulk Cadherin Dynamics and the Stability of Individual Cadherin Clusters during Convergent Extension. Mol. Biol. Cell 33 (ed Hardin, J.) br26. issn: 1059-1524, 1939-4586 (2022).

49. Huebner, R. J. et al. Mechanical Heterogeneity along Single Cell-Cell Junctions Is Driven by Lateral Clustering of Cadherins during Vertebrate Axis Elongation. eLife 10. issn: 2050-084X (2021).

50. Nagaoka, T. et al. The Wnt/Planar Cell Polarity Pathway Component Vangl2 Induces Synapse Formation through Direct Control of N-Cadherin. Cell Rep. 6, 916–927. issn: 22111247 (2014).

51. Balaraju, A. K., Hu, B., Rodriguez, J. J., Murry, M. & Lin, F. Glypican 4 Regulates Planar Cell Polarity of Endoderm Cells by Controlling the Localization of Cadherin 2. Development 148, dev199421. issn: 0950-1991, 1477-9129 (2021).

52. Ulrich, F. et al. Wnt11 Functions in Gastrulation by Controlling Cell Cohesion through Rab5c and E-Cadherin. Dev. Cell 9, 555–564. issn: 15345807 (2005).

53. Petridou, N. I., Grigolon, S., Salbreux, G., Hannezo, E. & Heisenberg, C.-P. Fluidization-Mediated Tissue Spreading by Mitotic Cell Rounding and Non-Canonical Wnt Signalling. Nat. Cell Biol. 21, 169–178. issn: 1465-7392, 1476-4679 (2019).

54. Mirkovic, I. et al. Nemo Kinase Phosphorylates *ε*-Catenin to Promote Ommatidial Rotation and Connects Core PCP Factors to E-Cadherin–*ε*-Catenin. Nat. Struct. Mol. Biol. 18, 665–672. issn: 1545-9993, 1545-9985 (2011).

55. Dohn, M. R., Mundell, N. A., Sawyer, L. M., Dunlap, J. A. & Jessen, J. R. Planar Cell Polarity Proteins Differentially Regulate Extracellular Matrix Organization and Assembly during Zebrafish Gastrulation. Dev. Biol. 383, 39–51. issn: 00121606 (2013).

56. Tatin, F. et al. Planar Cell Polarity Protein Celsr1 Regulates Endothelial Adherens Junctions and Directed Cell Rearrangements during Valve Morphogenesis. Dev. Cell 26, 31–44. issn: 15345807 (2013).

57. Warrington, S. J., Strutt, H. & Strutt, D. The Frizzled-Dependent Planar Polarity Pathway Locally Promotes E-Cadherin Turnover via Recruitment of RhoGEF2. Development 140, 1045– 1054. issn: 1477-9129, 0950-1991 (2013).

58. Dos-Santos Carvalho, S., et al. Vangl2 Acts at the Interface between Actin and N-Cadherin to Modulate Mammalian Neuronal Outgrowth. eLife 9, e51822. issn: 2050-084X (2020).

59. Cavey, M., Rauzi, M., Lenne, P.-F. & Lecuit, T. A Two-Tiered Mechanism for Stabilization and Immobilization of E-Cadherin. Nature 453, 751–756. issn: 0028-0836, 1476-4687 (2008).

60. Kale, G. R. et al. Distinct Contributions of Tensile and Shear Stress on E-Cadherin Levels during Morphogenesis. Nat. Commun. 9, 5021. issn: 2041-1723 (2018).

61. Lecuit, T. & Yap, A. S. E-Cadherin Junctions as Active Mechanical Integrators in Tissue Dynamics. Nat. Cell Biol. 17, 533–539 (2015).

62. Valdivia, L. E. et al. Lef1-Dependent Wnt/*ε*-Catenin Signalling Drives the Proliferative Engine That Maintains Tissue Homeostasis during Lateral Line Development. Development 138, 3931– 3941. issn: 1477-9129, 0950-1991 (2011).

63. Olivera-Martinez, I., Harada, H., Halley, P. A. & Storey, K. G. Loss of FGF-Dependent Mesoderm Identity and Rise of Endogenous Retinoid Signalling Determine Cessation of Body Axis Elongation. PLoS Biol. 10 (ed Stemple, D. L.) e1001415. issn: 1545-7885 (2012).

64. Weber, M., Mickoleit, M. & Huisken, J. Multilayer Mounting for Long-Term Light Sheet Microscopy of Zebrafish. J. Vis. Exp. issn: 1940-087X (2014).

65. Nagarajan, S., Bardhan, S. & Naganathan, S. R. Light Sheet Microscopy Imaging and Mounting Strategies for Early Zebrafish Embryos. J. Vis. Exp., 66735. issn: 1940-087X (2024).

66. Hörl, D., et al. BigStitcher: reconstructing high-resolution image datasets of cleared and expanded samples. Nature Methods 16, 870–874. issn: 1548-7091. 10.1038/s41592-019-0501-0 (2019).

67. Guo, M. et al. Rapid Image Deconvolution and Multiview Fusion for Optical Microscopy. Nat. Biotechnol. 38, 1337–1346. issn: 1087-0156, 1546-1696 (2020).

68. Pietzsch, T., Saalfeld, S., Preibisch, S. & Tomancak, P. BigDataViewer: Visualization and Processing for Large Image Data Sets. Nat. Methods 12, 481–483. issn: 1548-7091, 1548-7105 (2015).

69. Wolny, A. et al. Accurate and versatile 3D segmentation of plant tissues at cellular resolution. eLife 9, e57613 (2020).

70. Bakdash, J. Z. & Marusich, L. R. Repeated Measures Correlation. Frontiers in Psychology 8, 456 (2017).

