## Supplementary Note for "An adhesion-dependent process terminates convergence flows in zebrafish embryos"

### Somite and cell shape analysis from tracked nuclei

Supplementary information for *An adhesion-dependent process terminates convergence flows in zebrafish embryos*


### Somite and cell shape analysis from tracked nuclei

#### Overview

We describe the shape of a somite and the average shape of its cells by tensors computed from the positions of the tracked nuclei, following Naganathan et al., Nature, 2022. The analysis proceeds in seven steps (Fig. M1). (1) The nuclear positions are expressed in body axes defined by the notochord. (2) Shapes are described by a shape tensor, defined once for the somite and for the cells. (3) The somite shape is obtained from the convex hull of the nuclei. (4) The average cell shape is estimated from the arrangement of neighbouring nuclei, using a Voronoi tessellation. (5) This cell shape estimate is corrected for a bias that depends on the somite shape. The correction is calibrated on somites in which both the nuclei and the cells were segmented. (6) Somite and cell shapes are expressed in a frame that rotates with the somite about the anteroposterior axis that is set by the notochord. (7) The shapes are converted into lengths along the three axes, and the difference between the change of somite shape and the change of cell shape measures the contribution of cell rearrangements. The code is described at the end of this section.

#### Step 1. Nuclear positions and body axes

Nuclei of somite 3 were tracked in Mastodon (Materials and Methods, Cell tracking analysis), every 2 min. The exported positions, in pixels, were converted to µm with the pixel size of each acquisition (0.17 µm for the wild-type and *cdh2* morphant movies, 0.2959 or 0.3187 µm for the *cdh2* mRNA movies, the same in $x$, $y$ and $z$ in the exported coordinates). Each nucleus $i$ present in frame $t$ has a position $\mathbf{x}_i(t)$. Links between consecutive frames identify the same nucleus over time, and a dividing nucleus is linked to both daughters. Time $t = 0$ is the first tracked frame.

The body axes are defined by three orthogonal unit vectors (Fig. M2a). The anteroposterior (AP) unit vector $\hat{\mathbf{e}}_{\mathrm{AP}}$ points along the line through two points marked on the notochord, projected onto the imaging plane. The dorsoventral (DV) unit vector $\hat{\mathbf{e}}_{\mathrm{DV}}$ is the imaging axis $z$. The mediolateral (ML) unit vector is perpendicular to both, $\hat{\mathbf{e}}_{\mathrm{ML}} = \hat{\mathbf{e}}_{\mathrm{DV}} \times \hat{\mathbf{e}}_{\mathrm{AP}}$, and lies in the imaging plane. The component of a tensor $\mathbf{A}$ along the axes $a$ and $b$ is $A_{ab} = \hat{\mathbf{e}}_a \cdot \mathbf{A}\,\hat{\mathbf{e}}_b$. We mostly report diagonal components and write them with a single index, $A_a \equiv A_{aa}$.

#### Step 2. Shape tensors

All shapes in this analysis, of the somite and of the cells, are characterised in the same way. One first computes a second-moment tensor $\mathbf{M}$, which describes how far the material extends from its centre in each direction. For a solid body $B$ of volume $V$ and centre $\mathbf{x}_c$, $\mathbf{M}$ is given by

$$\mathbf{M} = \frac{1}{V} \int_B (\mathbf{x} - \mathbf{x}_c) \otimes (\mathbf{x} - \mathbf{x}_c)\, dV. \tag{M1}$$


[*]Corresponding author: sundar.naganathan@tifr.res.in

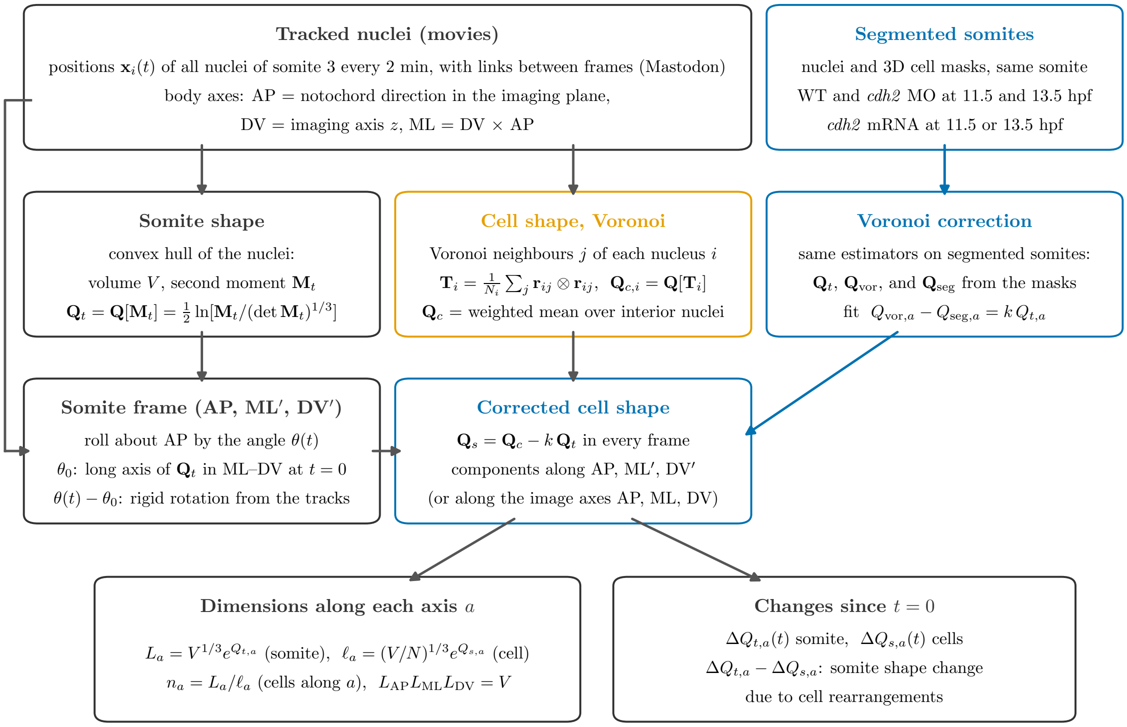


Figure M1: **Analysis pipeline.** From the tracked nuclei of a somite, the somite shape $\mathbf{Q}_t$, the corrected cell shape $\mathbf{Q}_s$, the lengths along the body axes and the contribution of cell rearrangements are estimated. The correction of the cell shape is calibrated on the segmented somites (right).

$\mathbf{M}$ is symmetric and positive definite, with eigenvalues $\lambda_k$ and orthonormal eigenvectors $\hat{\mathbf{n}}_k$, $k = 1, 2, 3$. The shape tensor is

$$\mathbf{Q}[\mathbf{M}] = \frac{1}{2} \ln \frac{\mathbf{M}}{(\det \mathbf{M})^{1/3}} = \sum_{k=1}^{3} q_k\, \hat{\mathbf{n}}_k \otimes \hat{\mathbf{n}}_k, \qquad q_k = \frac{1}{2} \ln \lambda_k - \frac{1}{6} \sum_{l=1}^{3} \ln \lambda_l. \tag{M2}$$

The logarithm of a tensor is taken in its eigenbasis, as written on the right. The meaning of $\mathbf{Q}$ is simplest for a solid ellipsoid with semi-axes $a_k$. For this ellipsoid $\lambda_k = a_k^2/5$, and Eq. (M2) reduces to

$$q_k = \ln \frac{a_k}{\bar{a}}, \qquad \bar{a} = (a_1 a_2 a_3)^{1/3}. \tag{M3}$$

Here $\bar{a}$ is the radius of the sphere with the same volume. A body is elongated along the directions with $q_k > 0$ and compressed along those with $q_k < 0$, and $e^{q_k}$ is the ratio of its extent along $\hat{\mathbf{n}}_k$ to the diameter of the sphere of equal volume (Fig. M3a). A sphere has $\mathbf{Q} = 0$. Bodies with the same proportions and different sizes have the same $\mathbf{Q}$, and the trace of $\mathbf{Q}$ vanishes, $Q_{\mathrm{AP}} + Q_{\mathrm{ML}} + Q_{\mathrm{DV}} = 0$ (Fig. M3b). Stretching a body by factor $s_k$ along its principal axis changes $q_k$ by $\ln s_k - \frac{1}{3} \sum_l \ln s_l$ so that successive stretches along the principal axes add. For such a deformation the change of $\mathbf{Q}$ equals the traceless part of the logarithmic strain. A deformation along other axes in general rotates the principal axes of the body, and the change of $\mathbf{Q}$ then depends on the initial shape. Most of somite shape changes do occur along their principal axes so the change of shape tensor is a reasonable approximation of the overall deformation.

Together with the volume, $\mathbf{Q}$ defines a length along each axis $a$,

$$L_a = V^{1/3}\, e^{Q_a}, \qquad L_{\mathrm{AP}} L_{\mathrm{ML}} L_{\mathrm{DV}} = V. \tag{M4}$$

For an ellipsoid with its principal axes along the body axes, $L_a$ is proportional to its semi-axis along $a$ ($L_a = (4\pi/3)^{1/3} a_a$), so that $L_a$ is the edge of a box with the same volume and the same proportions (Fig. M3c).

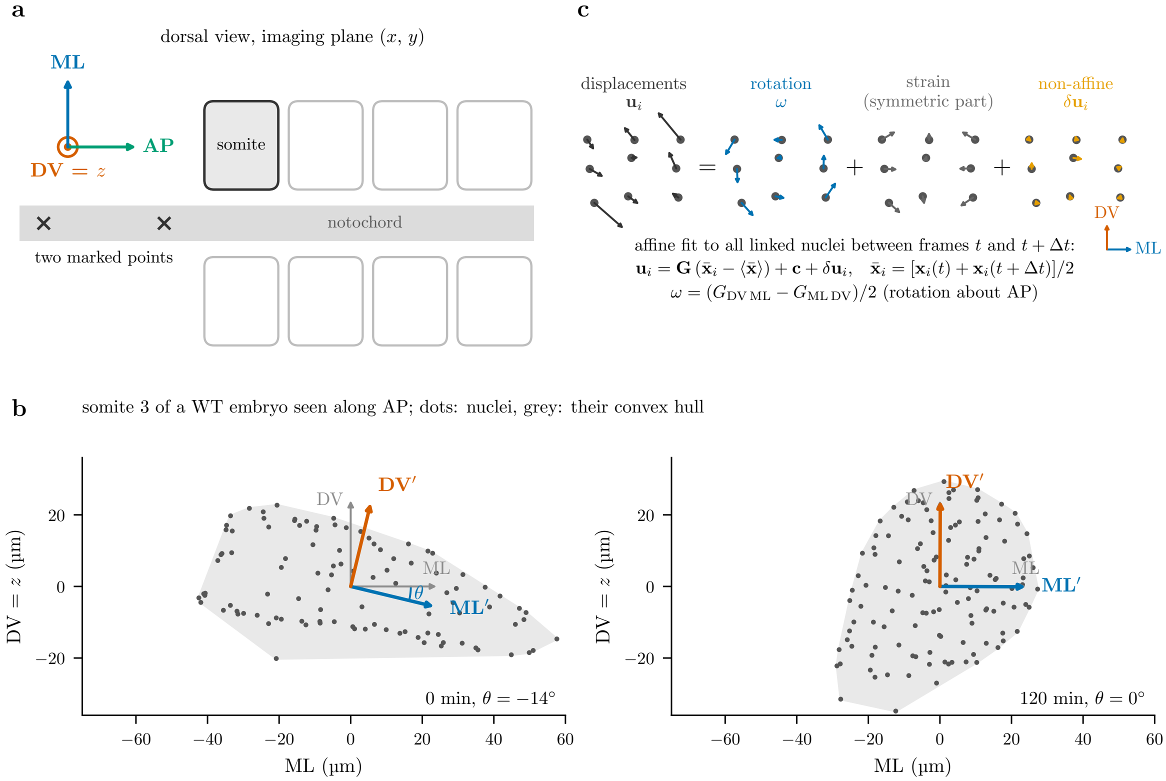


Figure M2: **Body axes and somite frame. a)** Dorsal view: AP along the notochord, ML in the imaging plane, DV along the imaging axis $z$. **b)** Nuclei of somite 3 of a wild-type embryo projected along AP onto the ML–DV plane, at 0 (11.5 hours post fertilisation (hpf)) and 120 min (13.5 hpf). Grey: image axes ML and DV. Colours: somite frame ML′ and DV′, rotated by $\theta$. **c)** The displacements of the nuclei between two frames are fitted by a uniform deformation, whose antisymmetric part is the rotation $\omega$ about AP. The residual is the non-affine displacement.

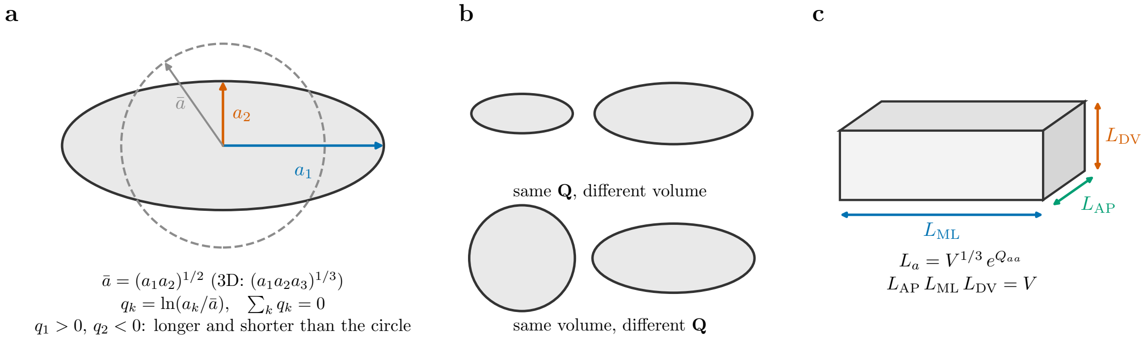


Figure M3: **Shape tensor. a)** An ellipse with semi-axes $a_1$ and $a_2$, and the circle of the same area, radius $\bar{a}$. The eigenvalues of $\mathbf{Q}$ are $q_k = \ln(a_k/\bar{a})$ and sum to zero. **b)** Bodies of different size with the same $\mathbf{Q}$, and bodies of the same size with different $\mathbf{Q}$. **c)** Lengths $L_a = V^{1/3} e^{Q_a}$ along the three axes, which are the edges of a box with the volume $V$ and the proportions given by $\mathbf{Q}$.

#### Step 3. Somite shape from the convex hull of the nuclei

In each frame, the somite is represented by the convex hull of its nuclei (Fig. M4a). The hull is filled exactly by the tetrahedra of the Delaunay tetrahedralisation of the nuclear positions. The volume $V$ and the second moment of the hull, Eq. (M1), are therefore sums over tetrahedra, computed exactly.

For a tetrahedron $T$ with vertices $\mathbf{v}_0, \ldots, \mathbf{v}_3$ and volume $V_T$,

$$\int_T \mathbf{x} \otimes \mathbf{x}\, dV = \frac{V_T}{20}\Big[\mathbf{S} \otimes \mathbf{S} + \sum_{m=0}^{3} \mathbf{v}_m \otimes \mathbf{v}_m\Big], \qquad \mathbf{S} = \sum_{m=0}^{3} \mathbf{v}_m, \tag{M5}$$

and the centre of the tetrahedron is $\mathbf{S}/4$. The sums over all tetrahedra are the volume $V = \sum_T V_T$, the centre $\mathbf{x}_c = \sum_T V_T\, \mathbf{S}_T/(4V)$ and the second moment $\mathbf{M}_t = V^{-1} \sum_T \int_T \mathbf{x} \otimes \mathbf{x}\, dV - \mathbf{x}_c \otimes \mathbf{x}_c$. The somite shape is $\mathbf{Q}_t = \mathbf{Q}[\mathbf{M}_t]$ (Eq. M2). The original implementation (Naganathan et al., Nature, 2022) estimated the same integral by Monte Carlo sampling of the hull. The exact sum removes this sampling noise.

The hull passes through the centres of the outermost nuclei and therefore excludes part of the outer cells. We tested the effect of the excluded part on the somite shape with the segmented somites of Step 5, where the somite can also be represented by the union of all segmented cells. The diagonal components of $\mathbf{Q}_t$ from the hull and from the segmented cells differ by 0.053 (root mean square over AP, ML$'$ and DV$'$ of 23 shapes of the wild-type and *cdh2* morphant somites, Fig. M5c). We therefore use the somite shape of the hull directly. The volume of the hull is smaller than that of the segmented somite, by a factor of 1.63 right after somite formation (11.5 hpf) and 1.62 at 120 min (13.5 hpf, means over the same shapes). The smaller volume reduces the absolute lengths of Step 7 uniformly, which scale as $V^{1/3}$, and leaves the shape tensors unchanged.

#### Step 4. Cell shape from the nuclei: Voronoi texture tensor

The average cell shape in the tracked movies was estimated from the positions of neighbouring nuclei with a texture tensor (Graner et al., Eur. Phys. J. E, 2008), as in Naganathan et al., Nature, 2022. Two nuclei $i$ and $j$ are taken as neighbours if their Voronoi regions share a face, which is the case if and only if they are joined by an edge of the Delaunay tetrahedralisation. For each nucleus $i$ with $N_i$ neighbours, and $\mathbf{r}_{ij} = \mathbf{x}_j - \mathbf{x}_i$, the texture tensor and the cell shape are

$$\mathbf{T}_i = \frac{1}{N_i} \sum_j \mathbf{r}_{ij} \otimes \mathbf{r}_{ij}, \qquad \mathbf{Q}_{c,i} = \mathbf{Q}[\mathbf{T}_i] \tag{M6}$$

(Fig. M4b). If the nuclei formed a regular arrangement with an isotropic texture that was then deformed uniformly by a deformation gradient $\mathbf{F}$, the texture would become $\mathbf{T}_i \propto \mathbf{F}\mathbf{F}^{\mathsf{T}}$ and $\mathbf{Q}_{c,i}$ would equal the traceless part of the logarithmic strain of that deformation. The texture tensor $\mathbf{T}_i$ therefore measures the cell shape. The somite average is

$$\mathbf{Q}_c = \frac{\sum_i w_i\, \mathbf{Q}_{c,i}}{\sum_i w_i}, \qquad w_i = (\det \mathbf{T}_i)^{1/2}. \tag{M7}$$

The weight $w_i$ scales as the cube of the distance between neighbours and is thus proportional to the volume per cell. Nuclei on the convex hull are excluded from the average, because their Voronoi regions are unbounded and all their neighbours lie on one side.

#### Step 5. Correction of the Voronoi cell shape with segmented cells

*Segmented somites.* To test the Voronoi estimate, we used somites in which the nuclei were detected (Mastodon) and the cells were segmented in 3D (PlantSeg, Materials and Methods, Measurement of extracellular volume fraction). The segmented somites were somite 3 of wild-type embryos (6 somites) and of *cdh2* morphant embryos (6 somites), each imaged right after somite formation (11.5 hpf) and 120 min later (13.5 hpf), with voxel size $0.2959 \times 0.2959 \times 0.8$ µm. In addition, *cdh2* mRNA-injected embryos were imaged at a single time point at 11.5 hpf (2 embryos, voxel $0.1947 \times 0.1947 \times 2$ µm) and at 13.5 hpf (1 embryo, voxel $0.17 \times 0.17 \times 2$ µm). The calibration set contains 27 shapes of 15 somites, two time points for each of the 6 wild-type and 6 morphant somites and one time point for each of the 3 mRNA embryos. In one wild-type somite at 11.5 hpf the segmentation is incomplete, with 54% of the nuclei inside a segmented cell, against 94–100% in the other 23 shapes of the wild-type and morphant somites. This shape enters the fit of $k$, which changes by less than 0.01 without it. The comparisons of somite shape and volume (Step 3) and of cell contacts use the other 23 shapes. Each embryo has its own notochord line, and all tensors of a somite are expressed in the same frame (Step 6).

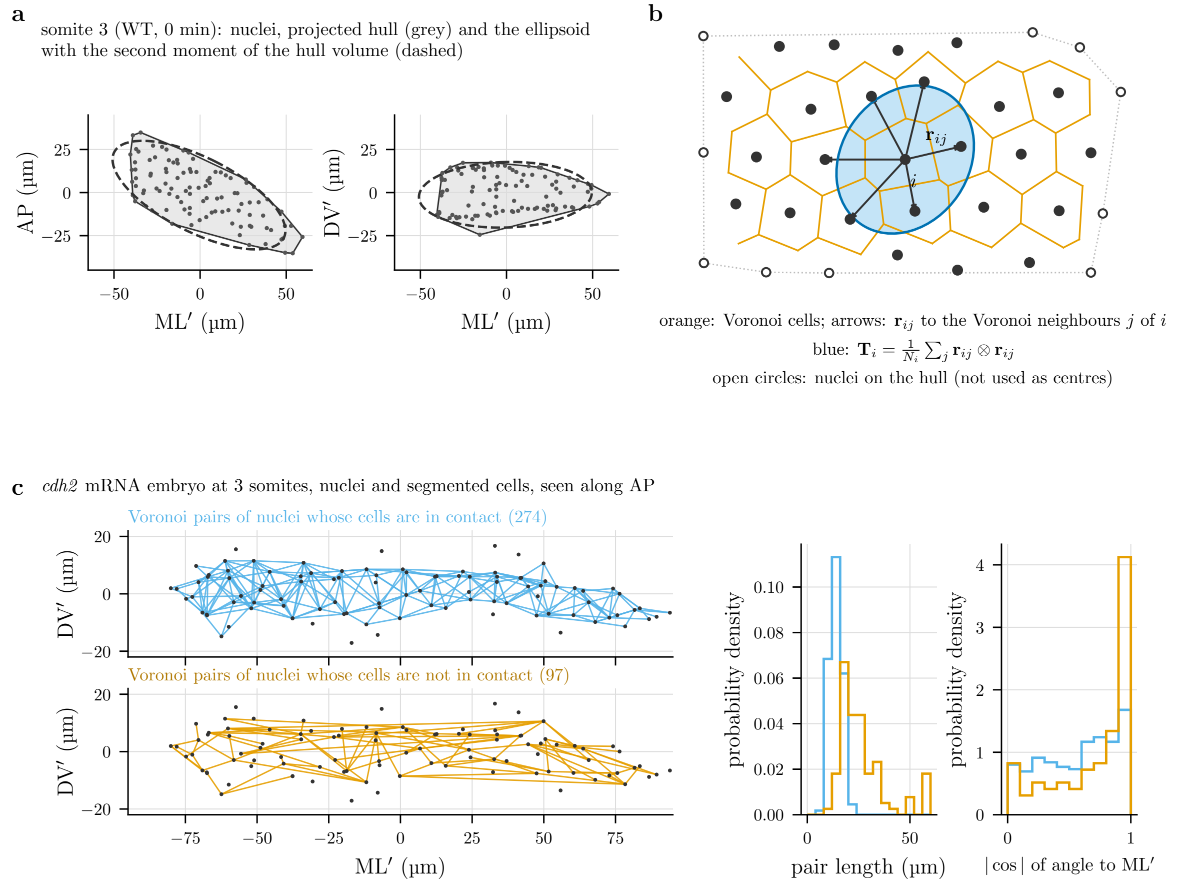


Figure M4: **Somite and cell shape from the nuclei. a)** Nuclei of somite 3 (first frame of a wild-type movie) with the outline of their convex hull and the ellipse of its second-moment tensor, in two projections. **b)** Voronoi neighbours of a nucleus $i$, the vectors $\mathbf{r}_{ij}$ and the ellipse of the texture tensor $\mathbf{T}_i$. Nuclei on the hull are excluded. **c)** Voronoi pairs of nuclei in a segmented somite of a *cdh2* mRNA embryo at the 3-somite stage (embryo E2, 98 nuclei), projected along AP. Top: pairs whose cells are in contact (274). Bottom: the remaining pairs (97). Shown are the pairs with both nuclei inside different segmented cells and at least one interior nucleus. Right: distributions of the pair length and of $|\cos|$ of the angle between the pair and ML′. Panel b of Fig. M2 and panel a use the wild-type movie of 2024.09.19, somite 3, left side.

*Cell shape from the segmentation.* Each segmented cell $c$ is a set of $n_c$ voxels with centres $\mathbf{y}_m$ and voxel size $\Delta_x \times \Delta_y \times \Delta_z$, so its volume is $v_c = n_c \Delta_x \Delta_y \Delta_z$. The second moment of cell $c$ is that of the union of its voxels,

$$\mathbf{M}_c = \frac{1}{n_c} \sum_m (\mathbf{y}_m - \bar{\mathbf{y}}_c) \otimes (\mathbf{y}_m - \bar{\mathbf{y}}_c) + \frac{1}{12} \operatorname{diag}(\Delta_x^2, \Delta_y^2, \Delta_z^2), \tag{M8}$$

where $\bar{\mathbf{y}}_c$ is the centre of the cell. The second term is the second moment of a single voxel. Masks with a long axis $4\sqrt{\lambda_{\max}} > 40\,\text{µm}$ or a volume above $5000\,\text{µm}^3$ were excluded as segmentation errors. The cell shape of the somite is the volume-weighted average

$$\mathbf{Q}_{\text{seg}} = \frac{\sum_c v_c\, \mathbf{Q}[\mathbf{M}_c]}{\sum_c v_c}. \tag{M9}$$

This average includes all segmented cells of the somite, also those of the outer, epithelial layer and those whose nucleus lies on the hull. For the comparison of somite shapes in Step 3, the segmented somite is the union of all masks. The second moment of this union follows from those of the cells, $\mathbf{M} = \sum_c v_c\, [\mathbf{M}_c + (\bar{\mathbf{y}}_c - \mathbf{Y}) \otimes (\bar{\mathbf{y}}_c - \mathbf{Y})] / \sum_c v_c$, with $\mathbf{Y}$ the volume-weighted centre of all cells.

*The bias of the Voronoi estimate.* In the same somites we computed $\mathbf{Q}_t$ from the hull of the nuclei (Step 3) and the Voronoi estimate $\mathbf{Q}_{\mathrm{vor}}$ from the nuclei (Step 4, identical to $\mathbf{Q}_c$ of the movies). Nuclei outside the imaged volume were discarded. The Voronoi estimate is more elongated along the long axes of the somite than the segmented cells, because the Voronoi pairs of nuclei and the pairs of cells in contact differ. We defined contacts between segmented cells as faces shared by two masks after each mask was expanded by up to 1 µm into the unlabelled space between cells. Between 63 and 66% of the Voronoi pairs of nuclei belong to cells in contact, and the Voronoi construction finds 81–83% of the contacts (means at the two time points over the wild-type and *cdh2* morphant somites). The remaining Voronoi pairs are longer than the contacts and oriented closer to the long axis of the somite. In the flat somite of a *cdh2* mRNA embryo at the 3-somite stage (Fig. M4c), 274 of the 371 Voronoi pairs belong to cells in contact. The other 97 pairs are on average twice as long as the contacts (28.6 against 14.0 µm), and the mean $|\cos|$ of their angle to $\mathrm{ML}'$ is 0.71, against 0.57 for the contacts and 0.5 for random orientations. In a flat somite a few cells thick, the neighbours of a cell also lie mostly in the plane of the somite. Both effects make $\mathbf{Q}_{\mathrm{vor}}$ more elongated than $\mathbf{Q}_{\mathrm{seg}}$ along the long axes of the somite, and the bias grows with the elongation of the somite.

*Calibration.* We found that the bias is proportional to the somite shape (Fig. M5a,b),

$$Q_{\mathrm{vor},a} - Q_{\mathrm{seg},a} = k\,Q_{t,a}, \tag{M10}$$

with a single coefficient $k$ for the three diagonal components $a$. We determined $k$ by least squares over all somites, time points and the three components together, $k = \sum x\,y / \sum x^2$ with $x = Q_{t,a}$ and $y = Q_{\mathrm{vor},a} - Q_{\mathrm{seg},a}$. A fit with an intercept has the same slope and an intercept of exactly zero, because the three diagonal components of each tensor sum to zero, so that the pooled means of $x$ and $y$ vanish. The 95% confidence interval was obtained by resampling the somites with replacement (2000 resamples), keeping all time points and components of a somite together. In the somite frame (Step 6) we find $k = 0.532$ (95% CI 0.48–0.59, correlation coefficient $r = 0.95$, residual root mean square 0.074), and in the image axes $k = 0.586$ (0.53–0.65, $r = 0.94$, residual 0.073). The corrected cell shape of the tracked somites is then, at every time point,

$$Q_{s,a}(t) = Q_{c,a}(t) - k\,Q_{t,a}(t), \tag{M11}$$

applied to the diagonal components in the frame in which $k$ was determined. $\mathbf{Q}_c$ is the average over the interior nuclei (Step 4), and $\mathbf{Q}_{\mathrm{seg}}$ is the average over all cells, so that the corrected shape $\mathbf{Q}_s$ estimates the mean shape of all cells of the somite. The calibration data cover somite 3 from its formation (11.5 hpf) to 120 min later (13.5 hpf). For the 180 min movies the same $k$ is used over the whole movie.

#### Step 6. Somite frame (tilt correction)

The cross-section of a somite in the ML–DV plane is elongated, its long axis is tilted with respect to the imaging plane, and the somite keeps rotating about the AP axis during the movie, in opposite senses on the left and right sides of the embryo. Components along the fixed ML and DV axes therefore mix the long and the short axis of the cross-section, by an amount that differs between somites and changes in time. To compare somites, we express all tensors in a frame that rolls with the somite about the AP axis (Fig. M2b). The axes of this frame are

$$\hat{\mathbf{e}}_{\mathrm{ML}'} = \cos\theta\,\hat{\mathbf{e}}_{\mathrm{ML}} + \sin\theta\,\hat{\mathbf{e}}_{\mathrm{DV}}, \qquad \hat{\mathbf{e}}_{\mathrm{DV}'} = -\sin\theta\,\hat{\mathbf{e}}_{\mathrm{ML}} + \cos\theta\,\hat{\mathbf{e}}_{\mathrm{DV}}, \tag{M12}$$

with $\hat{\mathbf{e}}_{\mathrm{AP}}$ unchanged, so that for any tensor $\mathbf{A}$

$$\begin{aligned} A_{\mathrm{ML}'} &= A_{\mathrm{ML}} \cos^2\theta + A_{\mathrm{DV}} \sin^2\theta + 2A_{\mathrm{ML\,DV}} \sin\theta\cos\theta, \\ A_{\mathrm{DV}'} &= A_{\mathrm{ML}} \sin^2\theta + A_{\mathrm{DV}} \cos^2\theta - 2A_{\mathrm{ML\,DV}} \sin\theta\cos\theta. \end{aligned} \tag{M13}$$

*Initial angle.* At $t = 0$, $\theta$ is chosen so that $\mathrm{ML}'$ lies along the long axis of the somite cross-section, which is the eigenvector of the ML–DV block of $\mathbf{Q}_t(0)$ with the larger eigenvalue. The angle is

$$\theta_0 = \frac{1}{2}\,\mathrm{atan2}\bigl(2Q_{t,\mathrm{ML\,DV}}(0),\ Q_{t,\mathrm{ML}}(0) - Q_{t,\mathrm{DV}}(0)\bigr). \tag{M14}$$

This angle is well defined when the cross-section is clearly elongated. In all tracked somites the difference between the two in-plane eigenvalues of $\mathbf{Q}_t(0)$ was at least 0.86.

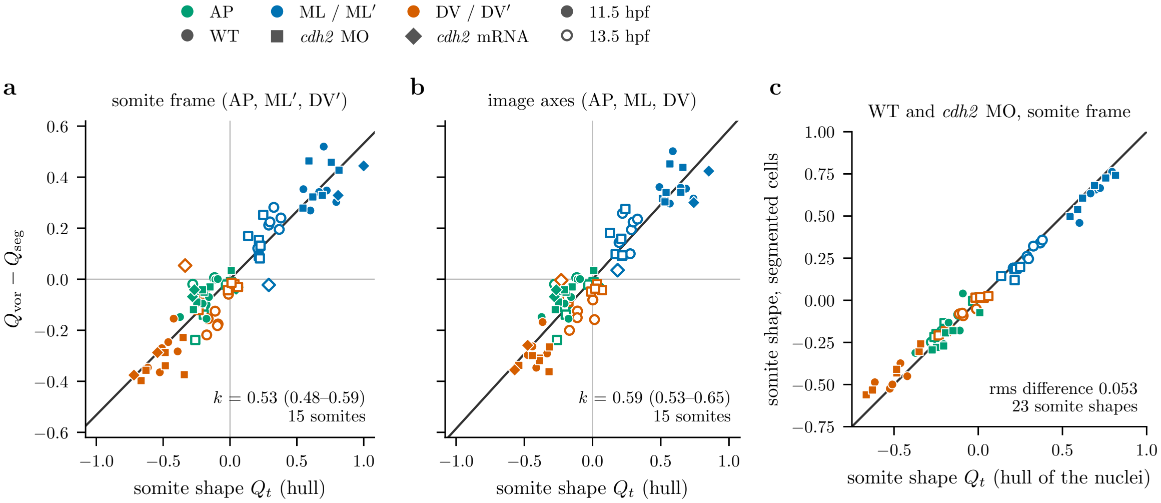


Figure M5: **Calibration of the Voronoi cell shape on segmented somites. a, b)** Difference between the Voronoi estimate and the segmented cell shape against the somite shape from the hull of the nuclei, for the three diagonal components (colours), in the somite frame (a) and in the image axes (b). Circles: somite 3 of wild-type embryos. Squares: somite 3 of *cdh2* morphants. Diamonds: *cdh2* mRNA embryos. Filled symbols: 11.5 hpf. Open symbols: 13.5 hpf. Lines: Eq. (M10) with the fitted $k$. **c)** Somite shape from the union of the segmented cells against the somite shape from the hull of the nuclei (somite frame, wild-type and *cdh2* morphant somites at 11.5 hpf and 13.5 hpf, 23 shapes). The line is the identity.

*Rotation from the tracks.* The angle then follows the rigid rotation of the nuclei about AP. For each pair of consecutive frames, the displacements $\mathbf{u}_i = \mathbf{x}_i(t + \Delta t) - \mathbf{x}_i(t)$ of all nuclei linked between the two frames are fitted by a uniform (affine) deformation of the somite (Fig. M2c),

$$\mathbf{u}_i = \mathbf{G}\,(\bar{\mathbf{x}}_i - \langle\bar{\mathbf{x}}\rangle) + \mathbf{c} + \boldsymbol{\epsilon}_i, \qquad \bar{\mathbf{x}}_i = \tfrac{1}{2}\big[\mathbf{x}_i(t) + \mathbf{x}_i(t + \Delta t)\big], \tag{M15}$$

by least squares for the $3 \times 3$ matrix $\mathbf{G}$ and the translation $\mathbf{c}$, where $\boldsymbol{\epsilon}_i$ is the residual (non-affine) displacement. The angle by which the somite rotates from ML towards DV in this step is the antisymmetric part of $\mathbf{G}$, $\omega = \frac{1}{2}(G_{\mathrm{DV\,ML}} - G_{\mathrm{ML\,DV}})$, and

$$\theta(t) = \theta_0 + \sum_{t' < t} \omega(t'). \tag{M16}$$

The midpoint $\bar{\mathbf{x}}_i$ is used as the position in the fit. With the start position $\mathbf{x}_i(t)$, random displacements such as localisation errors would bias the fitted $\mathbf{G}$ (regression to the mean). The same angle $\theta(t)$ is applied to $\mathbf{Q}_t$, $\mathbf{Q}_c$ and $\mathbf{Q}_s$, so that cells and somite are compared in the same frame. AP components are the same in both frames.

In the segmented somites of Step 5, $\theta$ was obtained at each time point from Eq. (M14) with the $\mathbf{Q}_t$ of that time point. When the cross-section is nearly round, as in some somites at 13.5 hpf, this angle is poorly defined. The fit in the image axes, which is independent of $\theta$, has a similar coefficient ($k = 0.586$ against 0.532).

*Image axes.* For $\theta = 0$ the somite frame reduces to the image axes AP, ML and DV of Step 1, aligned with the notochord. All results were computed in both frames, each with the $k$ fitted in that frame.

### Step 7. Lengths along the axes, number of cells and rearrangements

The somite length along axis $a$ is given by Eq. (M4) with the volume $V$ and shape $\mathbf{Q}_t$ of the hull. The average cell length is defined in the same way, with the volume per cell $V/N$, where $N$ is the number of nuclei, and the cell shape $\mathbf{Q}$. The number of cells along axis $a$ is the ratio of the two lengths,

$$L_a = V^{1/3} e^{Q_{t,a}}, \qquad \ell_a = \left(\frac{V}{N}\right)^{1/3} e^{Q_a}, \qquad n_a = \frac{L_a}{\ell_a} = N^{1/3}\, e^{Q_{t,a} - Q_a}. \tag{M17}$$

We computed $\ell_a$ and $n_a$ both with the Voronoi estimate, $\mathbf{Q} = \mathbf{Q}_c$, and with the corrected cell shape, $\mathbf{Q} = \mathbf{Q}_s$. By construction, $L_a = n_a \ell_a$, so that a change of somite length is the sum of a change of cell length and a change of the number of cells along the axis (Fig. M6),

$$\Delta \ln L_a = \Delta \ln \ell_a + \Delta \ln n_a, \qquad \Delta \ln n_a = \tfrac{1}{3} \Delta \ln N + \Delta Q_{t,a} - \Delta Q_a, \tag{M18}$$

where $\Delta f(t) = f(t) - f(0)$. The number of cells along an axis changes either because the total number of cells changes (first term) or because cells change their arrangement, at a fixed total number, so that there are fewer cells along one axis and more along another (second term). We therefore use the difference of shape changes,

$$\Delta Q_{t,a} - \Delta Q_{s,a}, \tag{M19}$$

as the contribution of cell rearrangements to the somite shape change, as in Naganathan et al., Nature, 2022. This contribution includes exchanges of neighbours and every other process that changes the arrangement of cells. The absolute values of $L_a$ and $\ell_a$ are smaller than those of the segmented cells and somites, because the hull volume is smaller than the segmented volume (Step 3), and the volume cancels in their ratio $n_a$.

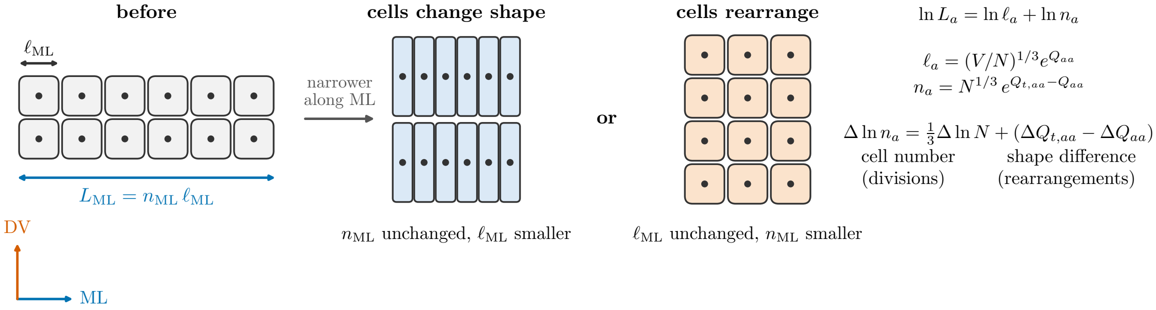


Figure M6: **Somite length, cell length and number of cells along an axis.** The somite length along ML is $L_{\mathrm{ML}} = n_{\mathrm{ML}} \ell_{\mathrm{ML}}$. The somite can narrow by the same factor either by a change of cell shape at a constant number of cells across it (left), or by a rearrangement of cells at constant cell shape, which reduces the number of cells across it and increases the number along another axis (right).

### Statistics

For every movie, all quantities are computed in every frame, and changes are taken relative to the first frame. Curves show the mean ± s.e.m. over somites (one somite per movie) at each time point where at least two somites are available. Values at the end of the movies are read at 178 min, the last frame of the 180 min movies. Figures 4h–i and S9a–d show the 180 min movies in the somite frame, three somites per condition, with $t = 0$ at 11.5 hours post fertilisation, when somite 3 forms.

### Code

The analysis was written in Python (NumPy, SciPy, pandas, Matplotlib, tifffile) and is available as the package `somite_shape_analysis` at https://github.com/swethan139/CE_Stop. The module `somite_shapes` contains one function for each operation above: shape tensors and rotations (`tensors.py`, Eqs. M2 and M13), body axes, affine fit and somite frame (`frames.py`, Eqs. M14–M16), the convex hull (`somite.py`, Eq. M5), the Voronoi texture and the segmented cells (`cells.py`, Eqs. M6–M9), the contacts between segmented cells (`contacts.py`, Step 5), lengths (`dimensions.py`, Eq. M17) and the correction (`correction.py`, Eqs. M10 and M11). The first three scripts compute the shapes in the tracked movies, the calibration on the segmented somites, and the corrected shapes, lengths and group statistics in both frames. The fourth script compares the Voronoi pairs of nuclei with the contacts between segmented cells. The fifth script writes a data table and a plot for each data panel of Figures 4h–i, S9a–d and of this Note.
